# A Critical Role for the WAVE Regulatory Complex in Clustered Protocadherin-Dependent Neurite Self-Avoidance

**DOI:** 10.64898/2026.12.11.773322

**Authors:** Erin K Flaherty, Junqiang Ye, Chloe Palumbo, Tristan Szapary, Yvette Somersel, Laudan Nikoobakht, Tom Maniatis

## Abstract

Clustered protocadherin proteins (cPCDHs) provide individual neurons with a cell surface protein “barcode” required for neurite self-recognition and self-avoidance. Protocadherin dimers on apposing plasma membranes of neurites of the same neuron engage in specific homophilic interactions, resulting in the formation of a protein self-recognition “lattice” between neurites of the same neuron. The assembly of an extended lattice leads to a transition from adhesion to repulsion; however, the mechanisms required for repulsion are poorly understood. Here, we report the results of an unbiased in vivo protein proximity screen using BioID2 to identify proteins that interact with the PCDHα intracellular domain (ICD) in neurons during development. We show that the cytoplasmic WAVE Regulatory Complex (WRC) binds to the ICD of Pcdhα proteins through a 6 amino acid “**W**AVE” **I**nteraction **R**ecognition **S**equence (WIRS) motif. This interaction is required for neurite self-avoidance in primary cortical neurons, and deletion of the WIRS motif in mice results in altered neural circuit assembly indistinguishable from that of Pcdhα deletion mutants. We conclude that the WAVE regulatory complex plays a critical role in cPCDH mediated neuronal repulsion and proper self-avoidance. We propose that the engagement of Pcdhα ICD with the WAVE complex provides the force required for protocadherin alpha dependent neurite self-avoidance.

## INTRODUCTION

A fundamental requirement for functional neural circuit assembly during brain development is the ability of individual neurons to distinguish between self and non-self as a means of avoiding the formation of self-synapses (autapses), neuronal clumping during the projection of axons, and neuronal tiling defects^1^. In vertebrate organisms, the stochastic expression of clustered protocadherin (cPcdh) genes provides a cell surface recognition code for individual neurons through complex transcriptional mechanisms of stochastic gene expression in individual neurons^2^. The cPcdh locus is organized into three closely linked gene clusters, designated *Pcdhα*, *β*, and *γ,* which together encode 53 (human) or 58 (mouse) stochastically expressed “variable” exons and a set of independently regulated “C-type” cPcdhs (αC1-C2, & γC3-C5), all of which encode closely related, but distinct, protein isoforms consisting of six extracellular (EC) domains, a transmembrane domain, and a short intracellular domain^3^. The *Pcdhα* and *γ* gene clusters also contain three “constant” exons that encode the intracellular domain (ICD) of cPCDH proteins, which is required for self-avoidance^4,5^. The diversity generated by stochastic expression of distinct sets of cPcdh isoforms is functionally amplified by the nearly random formation of cPCDH protein dimers (αα, ββ, γγ, αβ, αγ, βγ), and the assembly of a protein “lattice” formed between contacting neurite membranes through “trans” interactions of apposing cPCDH dimers at the cell surface^6–8^. Engagement of neurites from different neurons would not be expected to form an extended lattice as a result of cPCDH dimer-dimer mismatches due to unique combinations of single-cell cPcdh expression between different neurons. This principle was established through in vitro cell adhesion studies showing that a single mismatch in cPCDH isoforms between cells expressing multiple cPCDH isoforms is sufficient to prevent homophilic cell-cell interactions^9^. By contrast, neurites from the same neuron would be expected to assemble extended matching lattices, leading to self-avoidance. The formation of an extended cPCDH lattice structure was confirmed by cryo-electron microscopic visualization on the surface of liposomes, and in cell lines expressing individual cPCDH isoforms using cryo-electron tomography^7,8^. These principles of cPCDH-mediated neuronal repulsion were recently demonstrated in neurons in a time-lapse study of the development of starburst amacrine cells, showing a time-dependent dissociation of the interactions between self, but not between non-self neurites^10^. Additional evidence for this model was provided by functional studies of cPcdh mutant mice, which have identified altered behaviors and neuronal wiring defects across several neuronal subtypes and multiple brain regions^11^.

The mechanisms underlying neurite repulsion following engagement of the cPCDH lattice at the interface between neurites of the same neuron are poorly understood. Both PCDHα and PCDHγ proteins have been shown to interact locally at the plasma membrane with proteins involved in endosomal trafficking^12–16^, signal transduction^17–22^, and actin remodeling in the context of dendrite arborization and neuronal migration^23,24^. For example, previous studies demonstrated that the cytoplasmic domains of PCDHα and PCDHγ proteins inhibit the cell-adhesion kinases Pyk2, FAK and PKC, thereby regulating the downstream pathways involved in dendrite arborization, spine morphogenesis, and neuronal migration^17–22^. The intracellular domains of cPCDHs also play a role in cell-surface delivery and endolysosomal trafficking of cPCDH proteins^12–16^. Previous studies have implicated PCDHα in WAVE-dependent cortical migration in a PCDHα knockdown mouse model, however, deletion of the entire Pcdhα gene cluster had no effect on cortical migration^23^. Although these studies establish multiple connections between cPCDH intracellular domains and cytoskeletal or trafficking pathways, they do not identify which interactions are required downstream of lattice-mediated self-recognition for neurite repulsion. In particular, the requirement for a defined cPCDH intracellular signaling motif during neuronal self-avoidance has not been tested using an endogenous in vivo genetic model.

Here, we use in vivo protein proximity labeling in mice to show that vertebrate PCDHα proteins bearing the WIRS domain directly interact with the WRC. The WRC has previously been shown to be recruited to distinct membrane sites through interaction with transmembrane proteins, regulating actin cytoskeletal dynamics by stimulating localized actin nucleating activity of the Arp2/3 complex^25^. Here we show that in mouse primary cortical neurons, deletion of all three cPcdh gene clusters results in a neuronal morphology defect that can be phenocopied by knockdown of multiple WRC proteins in wildtype primary neurons and rescued only by PCDHαC2 isoforms containing the WIRS motif. Consistent with the results in cultured neurons, we found that deletion of the WIRS in the Pcdhα ICD (PcdhαΔWIRS) in mice disrupts self-avoidance of olfactory sensory neurons and Purkinje neurons, as well as serotonergic neuron circuitry. We propose that PCDHα-mediated self-recognition leads to cytoskeletal remodeling to ensure proper neurite self-avoidance, through a process that requires the WAVE regulatory complex.

## RESULTS

### Generation of Pcdhα intracellular diversity

The constant region of Pcdhα transcripts can be alternatively spliced to generate three different isoforms: A-type, B-type, and O-type^26^ **(Fig. 1a)**. Pcdhα A-type isoforms encode the unique variable exon of each Pcdhα gene, which is spliced to three downstream constant exons that encode the intracellular domain (ICD) of the protein, and is shared by all the alternate and “C-type” Pcdhα genes. Pcdhα B-type isoforms are similar to A-type, but the B-type transcript has a shorter ICD generated by utilizing a 5’ splice site within the final constant exon, and a unique downstream 3’ splice site **(Fig. 1a)**. Pcdhα O-type isoforms contain only the unique variable exon of the Pcdhα gene. Each of the 12 alternate and 2 C-type Pcdhα genes can generate each of these alternative spliced forms in the mouse brain^26^. Pcdhγ transcripts only generate A-type and O-type isoforms.

**FIGURE 1:**
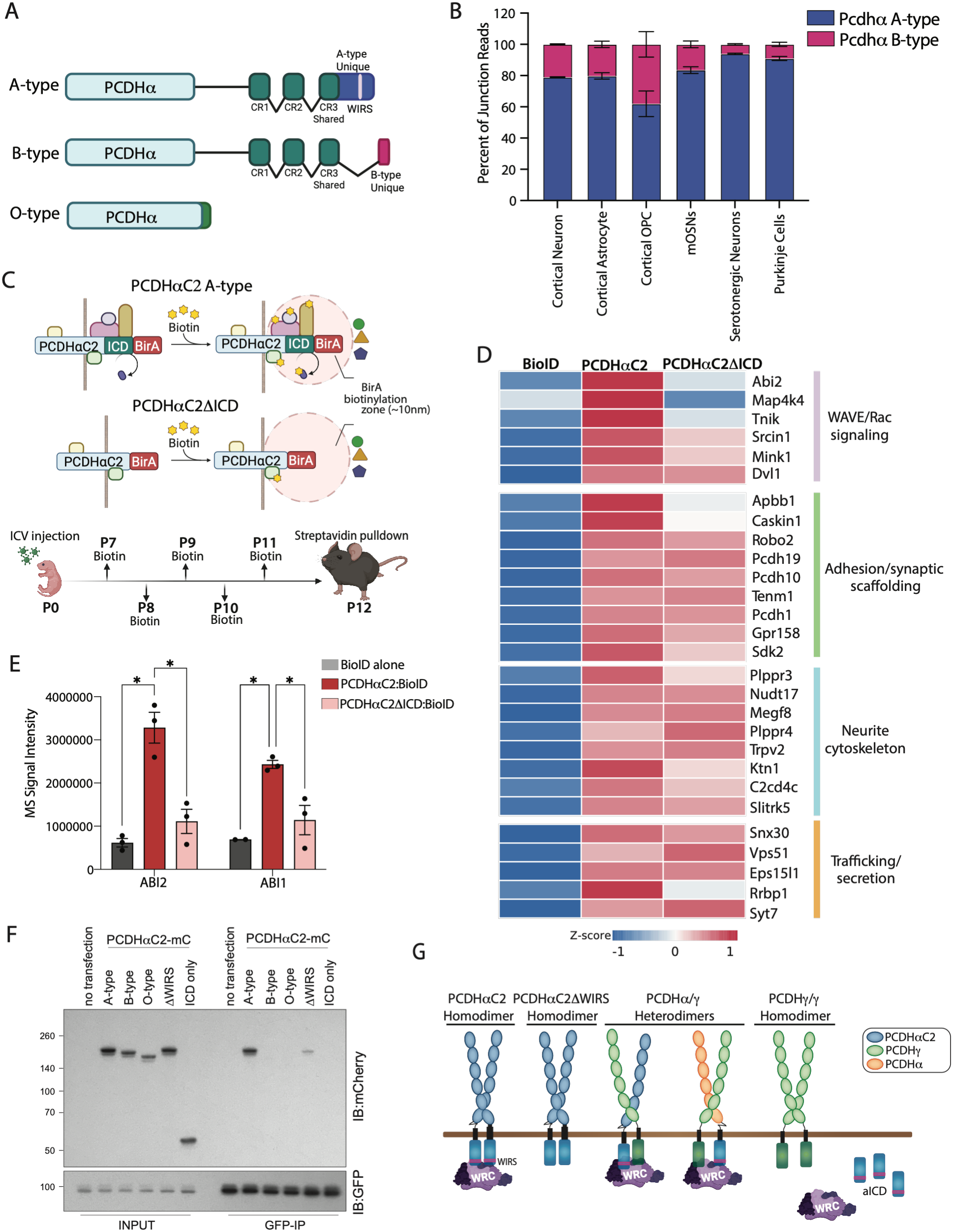
PCDHα A-type isoforms bind to the WAVE Regulatory Complex at the membrane. **(A)** Schematic of three isoforms, A-type, B-type, and O-type, generated by alternative splicing of each Pcdhα1-12 and PcdhαC1-C2 pre-mRNA. All alternative splice forms can be generated by each Pcdhα gene (CR = constant region, WIRS = WAVE interaction recognition sequnce); **(B)** Percent of total junction counts that identify Pcdhα A-type and B-type transcripts across neural cell types from publicly available RNAseq datasets^33–35,37^. Error bars represent standard error. **(C)** Schematic of the design and approach of in vivo protein proximity labeling of PCDHαC2 interacting proteins using BioID2. AAVs driven by the hSyn promoter were generated in which the BirA enzyme was fused to the C-terminus of the full-length PCDHαC2 A-type or the PCDHαC2ΔICD CDS. Following ICV injection into P0 mice, the mice were IP injected with biotin daily for 5 days (P7-P12). Upon biotin administration, the BirA enzyme biotinylates direct and indirect intracellular interactors within a 10-40nM radius, and identified through mass spectrometry. The thin brown box with dotted lines designates the plasma membrane. **(D)** Heatmap of mass spectrometry intensity z-score across constructs for the selected significant interactors. Proteins are clustered by functional classification on the right. **(E)** Signal intensity values of two WRC members, ABI1 and ABI2, across each condition within the BioID2 protein proximity labeling mass spectrometry dataset (n=3 mice per condition); **(F)** Co-immunoprecipitation of HEK293T cells stably expressing ABI2-eGFP with PCDH-mCherry fusion constructs. After 24hrs, ABI2-eGFP was pulled-down with anti-GFP magnetic beads, and the association of PCDHαC2 A-, B- and O-type and additional mutants were analyzed by Western blot using an anti-mCherry antibody (co-IP replicated in >3 independent experiments); **(G)** Schematic summary of all co-immunoprecipitation results. PCDHαC2 homodimers and mixed PCDHα/αC2 or PCDHα/γ dimers can engage with the WRC, while PCDHαC2 homodimers lacking a WIRS motif, Pcdhγ/γ dimers, and the PCDHα ICD alone do not engage the WRC. For gel source data, see Supplementary Figure 1.

The function of Pcdhα A- and B-type isoforms has been studied genetically in mice. Deletion of the entire Pcdhα gene cluster, the PcdhαC2 gene alone, or the Pcdhα constant exons results in a non-uniform distribution or clumping of serotonergic projections within their target regions in adult mice^27–30^. Moreover, deletion of the A-type-specific region of Pcdh*α* isoforms results in a serotonergic patterning defect similar to that observed in mice with a deletion of the entire Pcdh*α* gene cluster. In contrast, deletion of the B-type unique region has no effect on serotonergic circuitry^27^. Finally, deletion of the Pcdh*α* A-type unique region in mice results in deficits in spatial working memory and contextual fear conditioning, whereas deletion of B-type isoforms has no effect^31^. These observations show that the Pcdhα A-type unique region is required for proper circuit formation and mouse behavior during development.

To understand the mechanisms underlying the distinct Pcdh*α* A-type deletion phenotypes in mice, we investigated the expression profiles of these alternatively spliced Pcdh*α* isoforms. Using in situ single molecule RNA FISH probes specific to the Pcdh*α* A-type or B-type unique regions in mouse brains, we found that Pcdh*α* A-type and B-type isoforms are co-expressed in individual cells across multiple brain regions, including individual serotonergic neurons, and therefore are not expressed in an all-or-none fashion in individual neurons **(Extended Data Fig. 1a-b)**. Furthermore, previously published long and short-read RNA-seq datasets show that Pcdhα A-type isoforms are the most abundant form in human and mouse neurons **(Fig. 1b, Extended Data Fig. 1c-d)** ^32,33^. This data also reveals that Pcdhα isoform expression is regulated across cell types and across neuronal maturation^34^ **(Fig. 1b, Extended Data Fig. 1e-g)**. Notably, serotonergic neurons, Purkinje neurons, and olfactory sensory neurons all predominantly express Pcdh*α* A-type isoforms^35–37^ **(Fig. 1b).** As a result of the predominant expression of PCDHα A-type isoforms across neuronal cell types and the phenotypic deficits observed in Pcdh*α* A-type deletion mice, we focused on investigating the intracellular signaling pathways mediated by PCDHα A-type isoforms during neuronal development.

### Unbiased in vivo protein proximity labeling with BioID2 reveals PCDHα/WAVE regulatory complex interactions

To investigate the intracellular signaling mechanisms downstream of PCDHα A-type proteins, we performed an unbiased protein proximity labeling screen using BioID2 to identify proteins that interact with the PCDHα A-type ICDs through the formation of either stable complexes or transient interactions^38^. We focused on PCDHαC2 as it is the only PCDHα isoform that can reach the cell surface independently as cis-homodimers^9^. As a proof of principle study, we first confirmed lentiviral expression of PCDHαC2 A-type or PcdhαC2 O-type (PCDHαC2ΔICD) isoforms containing a C-terminal fusion of BirA did not alter the localization or expression of the PCDHαC2 protein in HEK293T cells, and we performed mass spectrometry of the biotinylated proteins following 16 hours of biotin exposure **(Extended Data Fig. 2)**. We identified 576 significantly interacting proteins in HEK293T cells expressing PCDHαC2 compared to the PCDHαC2ΔICD, which were enriched for RNA/DNA binding proteins and cytoskeletal-dependent transport **(Extended Data Fig. 3)**.

We then performed an in vivo protein proximity study in mice to identify the signaling mechanisms downstream of the PCDHα A-type protein in neurons during development. To identify proteins that interact with PCDHαC2 during early neural circuit formation, we performed intracerebroventricular (ICV) injections of P0 mice with a neuron-specific AAV expressing either PCDHαC2-BioID2, PCDHαC2ΔICD-BioID2 or BioID2 alone. Biotin was supplied through daily subcutaneous injections from P7-P12 to label proteins that interact with PCDHαC2 during this early developmental window^39^ **(Fig. 1c)**. Mass spectrometry of the biotinylated proteome identified 198 proteins significantly enriched for PCDHα A-type interactions compared to the BioID2 control **(Extended Data Table 2)**. Notably, we identified known PCDHαC2 A-type protein interactors, including other clustered protocadherins^40^, PYK2^41,42^, and ABI2^25^ **(Fig. 1d, Extended Data Fig. 4)**. Overall, the interacting proteins were enriched for proteins involved in the actin cytoskeleton, neuron development, protein transport, and cell adhesion **(Fig. 1d)**. Specifically, multiple proteins associated with the WAVE regulatory complex (WRC), Rac-mediated signaling, and WNT signaling were enriched for PCDHα A-type interaction in neurons during neurodevelopment in mice. We also identified 277 PCDH*α* A-type ICD enriched proteins with greater than 2-fold change over the PCDH*α*ΔICD, which include proteins involved in neuronal migration, cell projection organization, and actin remodeling, including two members of the WRC, ABI1 and ABI2. These two WRC proteins are among a small subset of significant interactors enriched in both the in vivo neuronal and the HEK293T datasets **(Fig. 1e, Extended Data Fig. 4, Extended Data Tables 1-2)**.

Among the PCDHα A-type interacting proteins identified in the BioID screen, the WAVE regulatory complex was a particularly notable candidate for functional follow-up studies based on several lines of converging evidence. First, multiple WRC components and some of their known interactors were significantly and reproducibly enriched in the BioID datasets. Second, among the cPCDHs, only the PCDHα A-type isoforms contain a WAVE Regulatory Complex Interaction Recognition Sequence (WIRS) in the cytoplasmic domain, providing a potential molecular explanation for why deletion of Pcdhα A-type but not Pcdhα B-type isoforms disrupts serotonergic circuit formation. More broadly, WIRS-mediated coupling of neuronal adhesion and guidance receptors to endocytosis and cytoskeletal remodeling is required for neuronal repulsion downstream of the ROBO and DCC receptors at the Drosophila midline, as well as in the organization of Drosophila photoreceptor axons^43–45^. Thus, unlike other pathways suggested by the interactome, the WRC offered a direct, motif-dependent mechanism linking PCDHα A-type isoform specificity to the cytoskeletal remodeling required for neurite repulsion and self-avoidance.

The WRC is a heteropentameric protein complex consisting of one copy each of WAVE1/2/3, ABI1/2/3, CYFIP1/2, NAP1 and HSPC300/Brick1^46^. The WRC regulates actin cytoskeletal dynamics in response to upstream signaling through recruitment to the plasma membrane, and release of the VCA region of the WAVE subunit, which allows WRC-mediated activation of the actin-nucleating activity of the Arp2/3 complex at distinct membrane sites^47^. PCDHα proteins were previously shown to interact with the WRC, and the WIRS motif is required to rescue cortical neuron migration deficits observed following Pcdhα shRNA-mediated knockdown, but this migration deficit was not observed in homozygous Pcdhα deletion mice^23,25^. Thus, the role of the Pcdhα gene cluster in cortical neuron migration is still unclear. We note that the requirement for WRC/PCDHα interactions has not been studied in the context of neuronal repulsion and self-avoidance, which is impacted by deletion of the entire Pcdhα gene cluster or deletion of only the Pcdhα constant region encoding the ICD^4,5,29,48,49^.

The interaction of PCDHα proteins with the WRC occurs through a 6 amino acid WIRS motif (FITFGK) located within the A-type unique region of the PCDHα ICD^25^ **(Fig. 1a)**. Consistent with this, only the PCDHαC2 A-type and not the B-type or O-type isoforms bind to ABI2 (a member of the WRC complex) in vitro, as only PCDHαC2 A-type could be pulled-down with ABI2 from an ABI2-eGFP stable HEK293T cell line transfected with various PCDHαC2 expression constructs. Deleting the WIRS motif from the PCDHα A-type ICD led to a substantial reduction in the interaction with ABI2 **(Fig. 1f)**. Importantly, the expression of a truncated PCDHα A-type ICD protein, which contains the WIRS motif but lacks a transmembrane domain and is distributed throughout the cell, does not interact with ABI2 **(Fig. 1f)**. These experiments show that both the WIRS motif and the transmembrane domain are required for the interaction of PCDHα A-type proteins with ABI2. PCDHα alternate isoforms (for example, PCDHα2 and α3), which are spliced to the same downstream constant exons as PCDHαC2 and therefore also contain the WIRS motif, also bind ABI2 in HEK293T cells **(Extended Data 5a)**. We also observed, an additional WRC member, CYFIP1, can also be pulled down with ABI2, demonstrating that ABI2 engages additional members of the WRC as expected **(Extended Data Fig. 5b)**.

When PCDHβ and PCDHγ proteins, which do not contain a WIRS motif, are expressed individually (e.g. PCDHβ13, PCDHβ16, PCDHγC3 and PCDHγC4), there is no significant interaction with ABI2 in the ABI2-eGFP stable HEK293T cells **(Extended Data Fig. 5b,c)**. However, in most neuronal cell types, PCDHα proteins are co-expressed with PCDHβ and PCDHγ proteins and the cPCDH proteins from each cluster form cis-heterodimers. Therefore, we asked whether PCDHβ and PCDHγ can access the WRC through PCDHαC2-mediated ABI2 interaction in our experimental system. Indeed, when co-expressed with PCDHαC2, both β13 and γC4 engage with ABI2 **(Extended Data Fig. 5c).** Similarly, both PCDHαC2 and PCDHα alternative isoforms can enable interaction between the non-interacting carrier PCDHγC3ΔEC1 and ABI2 (**Extended Data 5a)**. Collectively, our data demonstrate that cPCDH isoforms lacking a WIRS motif can engage with the WRC through dimerization with PCDHα A-type isoforms. Thus distributing WIRS contacts throughout the cPCDH lattice enables interactions with proteins in downstream cytoskeletal remodeling pathways **(Fig. 1g)**.

### PCDHα/WRC interaction mediates self-avoidance in primary mouse cortical neurons

Deletion of the Pcdhα A-type specific sequence in mice results in serotonergic circuit defects, while no change in serotonergic projections was observed in B-type isoform deletion mice^27^. We therefore asked whether the WRC is involved in mediating the neural repulsion required for self-avoidance downstream of the PCDHs. While the cPcdh gene cluster functions in self-avoidance across multiple cell types in vivo^50^, it is difficult to efficiently test hypotheses regarding the mechanisms of cPCDH-mediated signaling during neuronal repulsion in mouse models. We therefore developed an in vitro assay to screen for possible self-avoidance defects using primary cortical neurons bearing a tri-cluster protocadherin deletion, similar to the previously published evaluation of self-avoidance defects in cultured mouse starburst amacrine cells^51^.In mice, the self-avoidance phenotype impacted by Pcdh deletion models has been quantified by measuring the number of crossovers between neurites of the same neurons^51,52^; thus, we chose this measure to evaluate possible self-avoidance defects in culture. In mice, deletion of all three protocadherin gene clusters is embryonic lethal, but heterozygous tri-cluster deletion Pcdh mice (Pcdhαβγ^+/-^) can be crossed to obtain homozygous deletion E17.5 embryos^17^. A significant increase in the number of neurite crossover events at DIV 14 was observed in primary cortical neurons from homozygous Pcdh tri-cluster deletion (Pcdhαβγ^-/-^) mice. This increase remained significant following normalization for the total number of neurites **(Fig. 2a-d)**.

**FIGURE 2:**
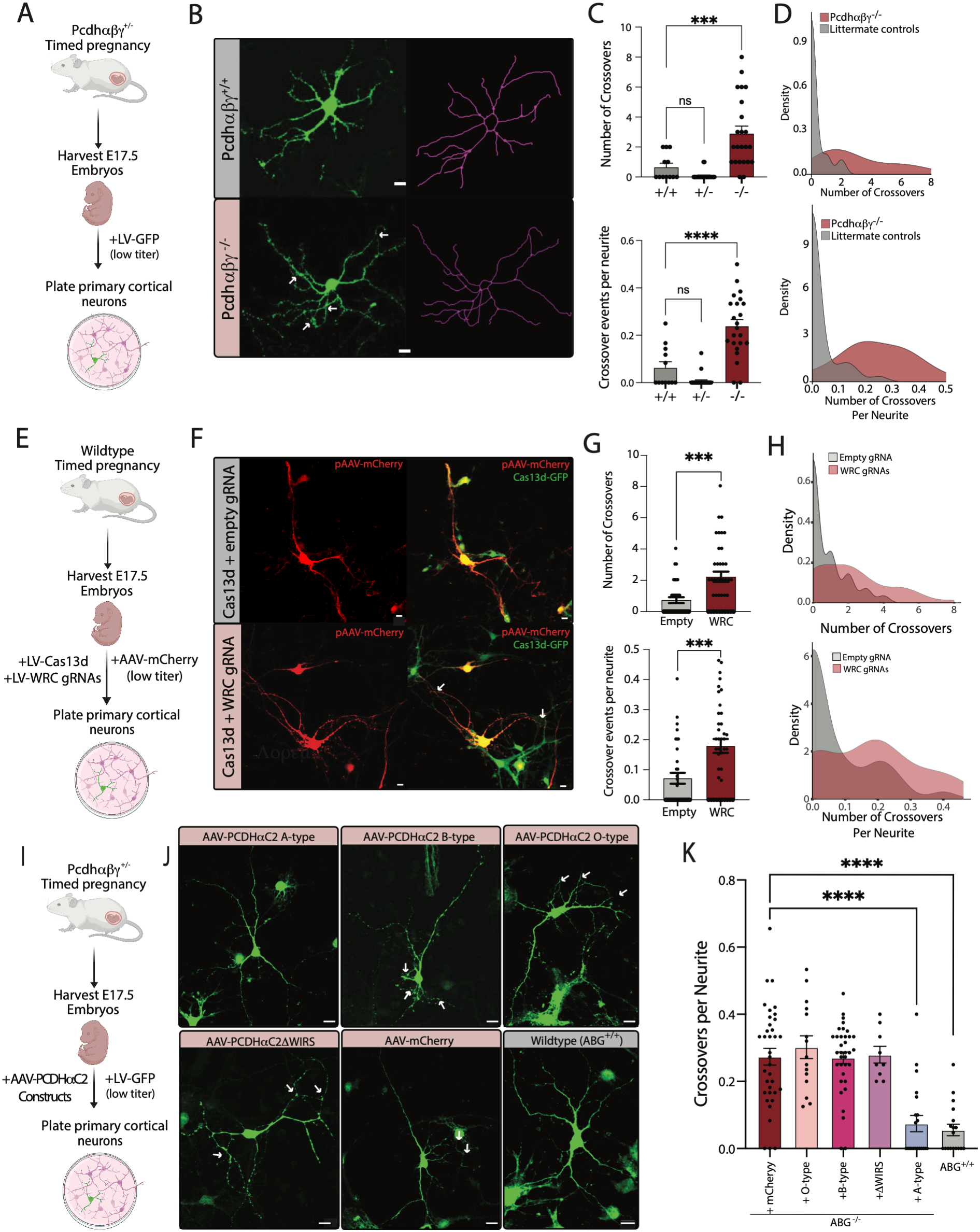
PCDHα-mediated self-avoidance of primary cortical neurons requires the WRC. **(A)** Schematic of an in vitro assay for self-avoidance using primary cortical neurons. Pcdhαβγ^+/-^ mice were crossed to obtain wildtype, Pcdhαβγ^+/-^, and Pcdhαβγ^-/-^ embryos, which were dissected, dissociated, and transduced with a low-titer lentivirus expressing GFP to obtain sparsely labeled primary cortical neurons. **(B)** Representative images of LV-GFP labeling (left) and neurite tracing (right) of individual wildtype (Pcdhαβγ^+/+^) and Pcdh homozygous tri-cluster deletion (Pcdhαβγ^-/-^) primary cortical neurons. Arrows indicate points of neurite crossover. **(C)** Quantification of the number of neurite cross-over events (top) and neurite crossover events per neurite (bottom) across genotypes (p = 0.002 (top), p=<0.0001 (bottom), n=12+/+, 27 +/-, and 23 -/- neurons per genotype, across three independent experiments); **(D)** Density distribution of neurite cross-over events (top) and neurite crossover events per neurite (bottom across genotypes); **(E)** Schematic self-avoidance assay following Cas13d mediated WRC knockdown in wildtype primary cortical neurons. Lentiviruses expressing Cas13d and either the empty or WRC targeting gRNAs were added to the neurons at plating. **(F)** Representative images of pAAV-CMV-mCherry labeled wildtype primary cortical neurons transduced with LV-Cas13d-GFP and lentiviruses with an empty gRNA backbone (top) or 3 WRC targeting gRNAs. Only neurons positive for the Cas13d lentivirus were used for tracing. Arrows indicate points of neurite crossover. **(G)** Quantification of the number of neurite cross-over events (top) and neurite crossover events per neurite (bottom) across conditions (p = 0.0003 (top), p = 0.0006 (bottom), n=34 empty gRNA, 39 WRC gRNA neurons per condition, across three independent experiments). **(H)** Density distribution of neurite cross-over events (top) and neurite crossover events per neurite (bottom) across conditions; **(I)** Schematic self-avoidance assay following transduction of hSyn-PCDHαC2 AAVs in Pcdhαβγ^-/-^ primary cortical neurons. AAVs expressing each of the PCDHαC2 alternatively spliced isoforms or mCherry were added to the neurons at plating. **(J)** Representative images of LV-GFP labeled Pcdhαβγ^-/-^ primary cortical neurons following transduction of hSyn-PCDHαC2 AAVs. Arrows indicate points of neurite crossover. **(K)** Quantification of the number of neurite cross-over events per neurite (Significant p-values both p<0.0001, n=36 mCherry, 21 A-type, 25 B-type, 15 O-type, 9 ΔWIRS, and 19 ABG+/+ neurons across three independent experiments). All scale bars represent 10uM. Statistical significance determined using ANOVA with Dunnett’s post-hoc test (C, K) or t-test (G). Error bars represent standard error. ns = not significant.

We used this neurite crossover assay to investigate whether knockdown of the WRC results in an increase in crossovers similar to that observed in Pcdhαβγ^-/-^ mice. We employed Cas13d-mediated knockdown of the WRC using gRNAs targeting three subunits (WAVE2, ABI2, and NAP2) of the WRC, and observed a ∼50% knockdown efficiency for each of the WRC members in wildtype primary cortical neurons 48 hours post-transduction **(Extended Data Fig. 6a-d)**^53^. Knockdown of the WRC in wildtype primary cortical neurons led to the same deficit observed in the Pcdhαβγ^-/-^ neurons - a significant increase in the number of neurite crossover events, which remained significant when normalizing for total neurite number **(Fig. 2e-h).** This suggests that the WRC is required to mediate normal neurite self-avoidance in vitro.

Several neuronal transmembrane proteins involved in neurodevelopment, including neuroligins, ROBOs and certain non-clustered PCDHs contain WIRS motifs, and they have been shown to interact with the WRC^25^. To determine whether specific interactions between clustered PCDHs and the WRC are required for self-avoidance, we asked whether AAV-mediated expression of PCDHαC2 A-type, B-type, PCDHαC2ΔWIRS, and O-type isoforms can rescue the increase in neurite crossovers observed in Pcdhαβγ^-/-^ deletion primary cortical neurons. Following 14 days of AAV expression, we found that only the PCDHαC2 A-type isoforms significantly decreased the number of neurite crossover events and thereby rescued neuronal morphology and self-avoidance deficits. Expression of PCDHαC2 B-type, PCDHαC2ΔWIRS, and O-type isoforms, which all lack the WIRS motif, did not significantly decrease the number of neurite crossovers **(Fig. 2i-k, Extended Data Fig. 6e)**. These observations provide additional evidence that specific interaction between PCDHα proteins and the WRC, through the WIRS motif, is required for normal neurite self-avoidance in cell culture.

### Deletion of the WIRS motif in mice alters neural circuit formation

To address the functional significance of the interaction between PCDHα proteins and the WRC during neural circuit formation, a PcdhαΔWIRS mouse was generated, in which the 6 amino acid WIRS motif is deleted **(Extended Data Fig. 7a-b)**. We confirmed that the total PCDHα protein level was unchanged in PcdhαΔWIRS mice **(Extended Data Fig. 7d)**. Furthermore, we found that Pcdhα A-type, B-type and O-type isoforms are all expressed in the cortex of PcdhαΔWIRS mice at levels equal to that observed in wildtype littermate controls **(Extended Data Fig. 7c)**. Using the PcdhαΔWIRS mice, we asked whether interaction between PCDHα proteins and the WRC is required for self-avoidance. Self-avoidance deficits have been observed in olfactory sensory neurons (OSNs)^4,49^ and Purkinje neurons^52^ following deletion of the Pcdhα gene cluster. We therefore examined self-avoidance of these neuronal subtypes in the PcdhαΔWIRS mouse. We visualized the projections of neurons innervating the olfactory glomeruli at P10 through intranasal delivery of an AAV expressing neuron-specific hSyn-GFP at P0 **(Fig. 3a)**. We observed clumping of the neuronal projections into the glomeruli of the olfactory bulb in the PcdhαΔWIRS mice **(Fig. 3b)**, which became even more evident later in development at P28 **(Extended Data Fig. 8a)**. A significant decrease in the percent area of the projections within individual glomeruli in both PcdhαΔWIRS and PcdhαICDΔ mice was observed **(Fig. 3c)**, a phenotype similar to previously observed in Pcdhαβγ^-/-^ mice^49^. In addition, PcdhαΔWIRS mice exhibited significantly smaller VGLUT2-labeled glomeruli compared to littermate controls **(Fig. 3d-f)**, consistent with the observation that deletion of the Pcdhα constant region resulted in smaller glomeruli^41^.

**FIGURE 3:**
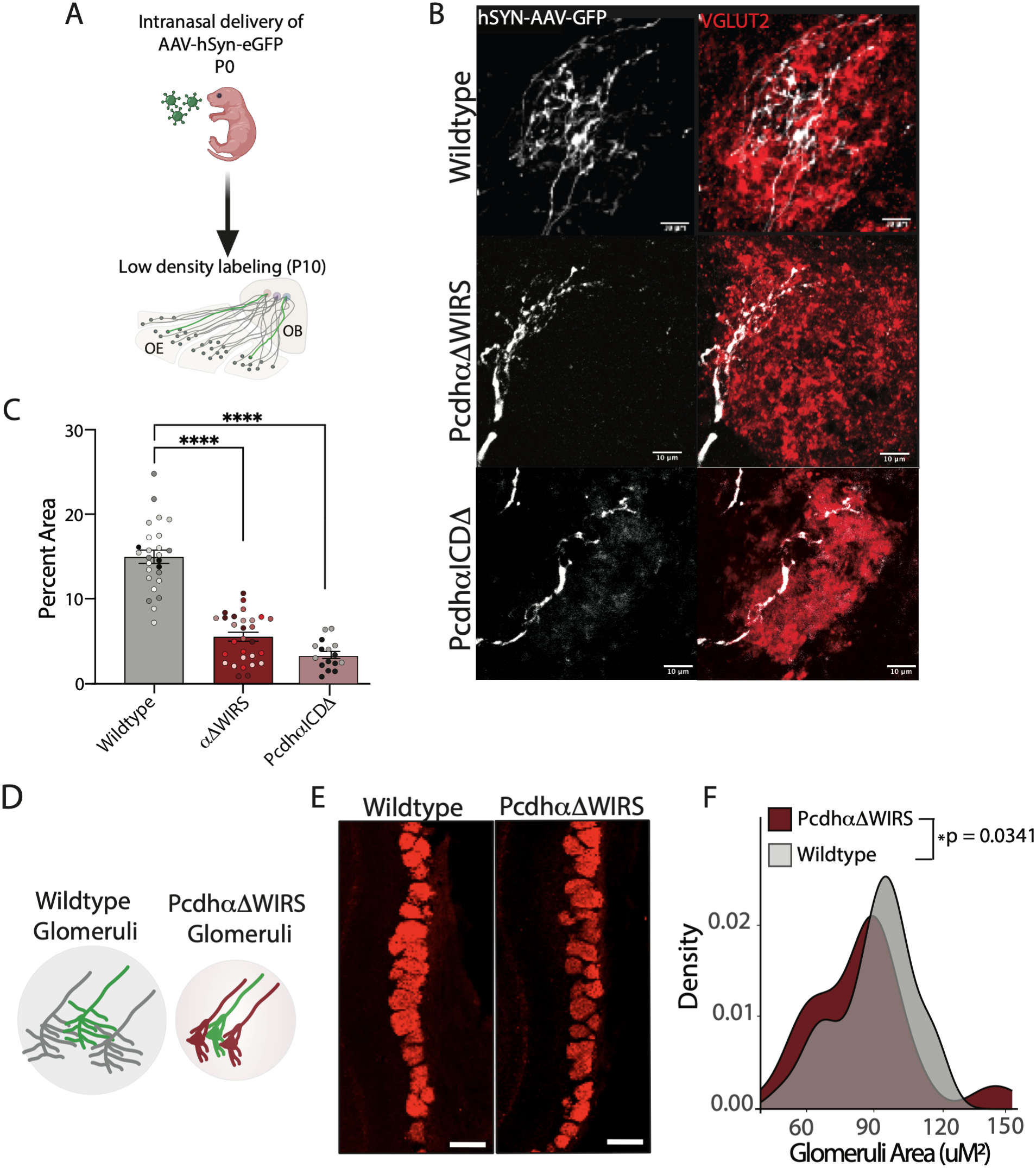
PCDHα-mediated self-avoidance of OSNs in mice requires the WIRS motif. **(A)** Schematic of the low-titer AAV-hSyn-eGFP labeling strategy used to visualize neurons projecting into the olfactory bulb. P0 mice were allowed to sniff 2ul of AAV-hSyn-eGFP, enabling intranasal delivery and labeling of neurons in the olfactory epithelium (OE) projecting into the mouse olfactory bulb (OB). **(B)** Representative 40x images of GFP labeled projections (left) and GFP labeled projections overlaid with VGLUT2 immunostaining of the glomeruli (right) from coronal sections of wildtype, PcdhαΔWIRS and PcdhαICDΔ mice at P10; **(C)** Quantification of the percent area covered by AAV-hSyn-GFP labeled projections within individual glomeruli at P10. (p<0.0001, 26 neurons from 5 WT mice, 29 neurons from 6 PcdhαΔWIRS mice, 16 neurons from 2 PcdhαICDΔ mice). **(D)** Schematic summary of the impact of WIRS deletion on neuronal projections into the mouse glomeruli in the olfactory bulb. **(E)** Representative 10x images of VGLUT2 labeled glomeruli in coronal sections of the olfactory bulb across genotypes; **(F)** Density distribution of the VGLUT2 labeled glomeruli area in wildtype and PcdhαΔWIRS glomeruli across four mice per genotype (p=0.0341). All scale bars represent 10 µm. All statistical significance was determined using a two-tailed t-test of the average from all neurons across each animal. Error bars represent standard error. ns = not significant.

To assess deficits in self-avoidance in Purkinje neurons, we performed ICV injection of P0 mice with an AAV expressing neuron-specific hSyn-GFP to achieve low-titer labeling of neurons throughout the brain, including the cerebellum **(Fig. 4a)**. At P35, we observed deficits in Purkinje neuron arborization, including disorganization of the dendritic arbors and significantly increased crossovers in the both PcdhαΔWIRS and PcdhαICDΔ mice **(Fig. 4b-d)**, consistent with the phenotype of Pcdhα deletion mice^52^. To better understand the impact of the WIRS deletion on Purkinje cell self-avoidance during development, we examined Purkinje cell morphology at P7, P14, P28 and P35 in both wildtype and PcdhαΔWIRS mice. Significant deficits in self-avoidance with clear arbor disorganization and increased neurite crossovers can be observed as early as P14 in the PcdhαΔWIRS mice, and these deficits persist through P28 and P35 **(Extended Data Fig. 8b-c)**. These observations, taken together, show that the interaction between Pcdhα and the WRC is required for normal self-avoidance across multiple stages of neuronal development and in multiple neuronal cell types in mice.

**FIGURE 4:**
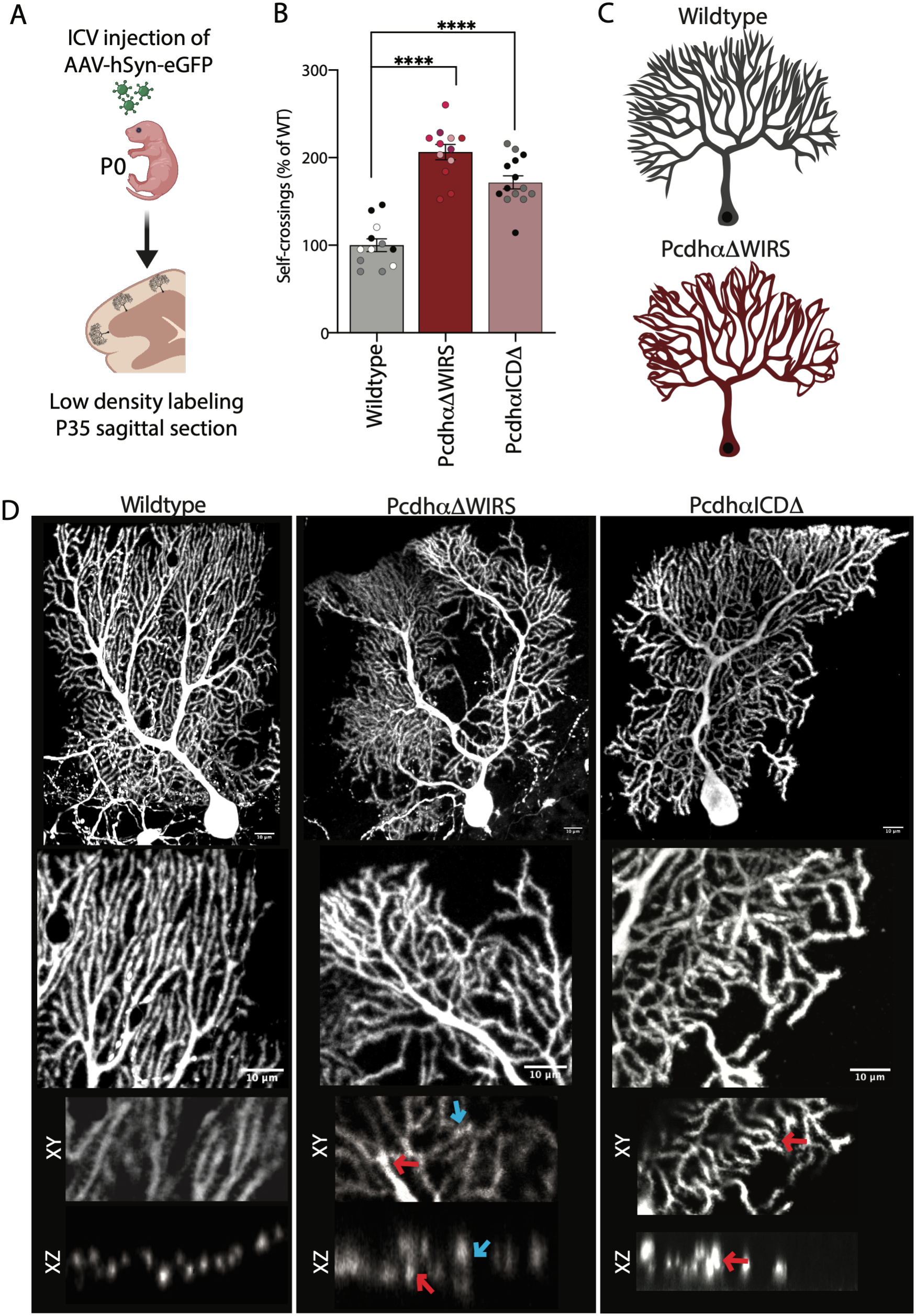
PCDHα-mediated self-avoidance of Purkinje cells in mice requires the WIRS motif. **(A)** Schematic of the low-titer labeling strategy in which ICV injection of the AAV-hSyn-eGFP was performed on P0 pups followed by imaging of Purkinje cells in sagittal sections of the cerebellum at P35. **(B)** Quantification of the self-crossings of Purkinje cell processes within 70×70μm regions of individual Purkinje neurons (p=<0.0001, n=12 neurons from 3 WT mice, n=12 neurons from 3 PcdhαΔWIRS mice, n=14 neurons from 2 PcdhαICDΔ mice). **(C)** Schematic summary of the impact of WIRS deletion on Purkinje cell self-avoidance, displaying wildtype neurons with well-distributed and organized projections and PcdhαΔWIRS mice with disorganized processes. **(D)** Representative image of GFP labeled Purkinje neurons within sagittal sections of the cerebellum at P35 (top), a zoomed-in image of the distal arborization (middle) and XY/XZ cross sections (bottom) of Purkinje cell projections in wildtype, PcdhαΔWIRS and PcdhαICDΔ mice. Arrows represent the site of a self-crossing event. All scale bars represent 10 µm. All statistical significance was determined using a two-tailed t-test of the average from all neurons across each animal. Error bars represent standard error. ns = not significant.

Previous studies have shown that PcdhαC2 is the predominant isoform expressed in serotonergic neurons^29^, and that Pcdhα A-type but not B-type isoforms are required for normal distribution of serotonergic neurons^5^. We therefore examined the serotonergic circuitry in the PcdhαΔWIRS mice as well. We observed a re-distribution and clumping of serotonergic fibers within the SLM of the CA1 region of the hippocampus in PcdhαΔWIRS mice **(Fig. 5a-b)**, consistent with previous studies, although slightly weaker^29^. These results demonstrate that the interaction between PCDHα proteins and the WRC is required for normal distribution of serotonergic neurons during development. Our findings suggest that the signaling mechanisms downstream of PCDHα-mediated neuronal self-avoidance and serotonergic circuit formation converge. However, given the intermediate serotonergic fiber distribution phenotype in PcdhαΔWIRS mice, WRC-independent mechanisms may contribute.

**FIGURE 5:**
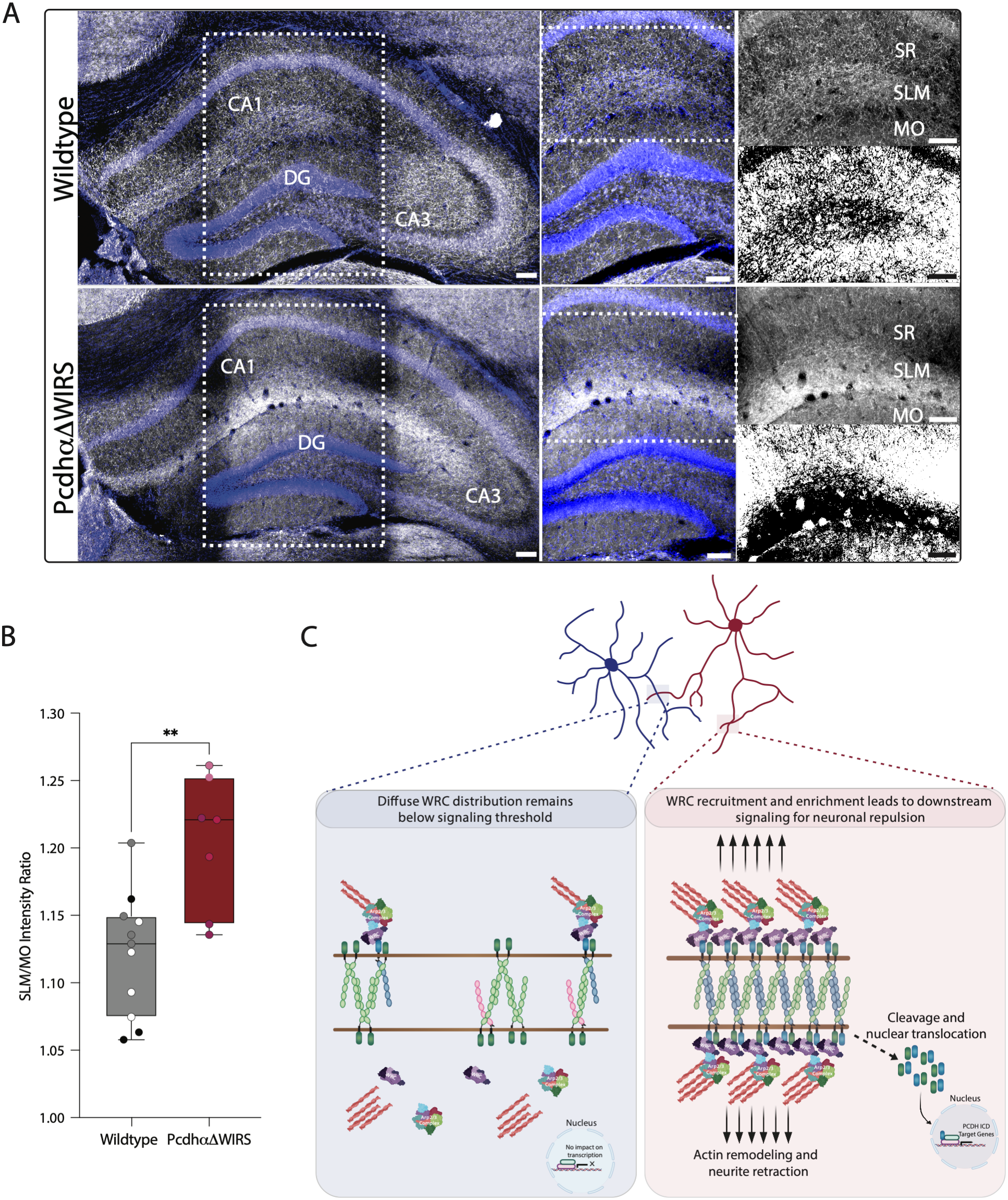
PCDHα-mediated serotonergic tiling requires the WIRS motif. **(A)** Representative images of 5-HT immunostaining of serotonergic projections (white) across the wildtype and PcdhαΔWIRS hippocampus in P35 mice (left), with a zoomed-in (middle) and binary representation (right) of the 5-HT signal for visualization. **(B)** Quantification of the 5-HT intensity in the SLM compared to the MO across genotypes (n= 11 WT sections and 7 PcdhαΔWIRS sections across 3 mice per genotype; box plot shows min to max values). All scale bars represent 100uM. **(C)** Schematic of a proposed model for neuronal repulsion. When processes from different neurons come into contact, mismatched cPCDH isoforms at the plasma membrane prevent the extension of the cPCDH lattice. This results in a diffuse distribution of the WRC at the membrane, which maintains these neurons below the threshold for active cytoskeletal remodeling, neuronal repulsion, and signaling of the cPCDH ICD (left). However, when two neurites from the same neuron come into contact, an extended cPCDH lattice forms through perfect matching of cPCDH isoforms. Lattice extension recruits and enriches the WRC at this specific site, leading to active cytoskeletal remodeling and neuronal repulsion. The cytoskeletal remodeling may also provide increased mechanical force, increasing the cleavage efficiency and nuclear translocation of the cPCDH ICD (right).

## DISCUSSION

The extracellular domains of the clustered protocadherins (cPCDHs) are required for highly specific self-recognition between neuronal processes from the same neuron during development^50^. Here, we functionally link the cPCDH protein lattice at the cell surface to self-avoidance through ICD-mediated remodeling of the actin cytoskeleton through a process involving the WAVE regulatory complex **(Fig. 5c)**. Recently, a live cell imaging study in mice demonstrated that starburst amacrine cells (SACs) exhibit interstitial bridges and self-retraction during dendrite morphogenesis, a process that concludes by post-natal day 21. Notably, the self-contacting bridges displayed longer lifetimes than non-self-contacting bridges, which required PCDHγ for proper self-retraction^10^. Thus, the authors proposed that cPCDH proteins are not necessary to form self-contacts but are required to convert self-recognition into neurite retraction. Consistent with this conclusion, we propose that the assembly of the cPCDH protein lattice between apposing membranes leads to the recruitment and enrichment of the actin remodeling machinery at self-contracting sites, providing the polymerization of the actin cytoskeleton required for dissociation of the cPCDH protein lattice and subsequent neurite repulsion **(Fig. 5c)**.

Similar to Notch/Delta signaling, cPCDH proteins undergo regulated intramembrane proteolysis, in which the extracellular domains of the protein are cleaved first by the metalloprotease ADAM10, followed by γ-secretase, resulting in the release of the intracellular domain, in a process that requires endocytosis^16,54–56^. In the case of the Notch/Delta complex, which interacts as single receptor–ligand pairs, endocytosis provides the pulling force necessary to expose the protease cleavage site necessary to generate release of the NOTCH ICD^57^. However, unlike NOTCH, the cPCDHs form extended dimeric protein lattices composed of cPCDH cis/trans tetramers, and thus may require both endocytosis and the repulsive force provided by WAVE complex/actin cytoskeleton^7,8,16^. In addition to cytoskeletal remodeling, we propose that PCDHα-mediated recruitment and enrichment of the WRC to the plasma membrane also provides the mechanical force that exposes the cPCDH protease cleavage sites, thereby coupling self-recognition to self-avoidance. In both the Notch/Delta and cPCDH cases, proteolytic cleavage also results in the translocation of the ICD to the nucleus, where it functions in transcriptional regulation^54,56,58,59^.

Previous studies demonstrated a role of additional cPCDH-interacting proteins in neuronal development. For example, both the alpha and gamma PCDHs regulate the activity of cytoskeletal regulators, including PyK2, FAK, PKC, and Rac1, and these interactions have been implicated in dendritic arborization and cortical neuron migration^18,19,23,41,42,60^. Notably, interactions with these cytoskeletal regulators has been shown to inhibit their kinase activities, resulting in increased activation of Rho GTPases, which contribute to active cytoskeletal reorganization through increased activation of the WRC and non-WRC-mediated mechanisms^18,23,41,42^. Our finding that the six amino acid WIRS motif in the PCDHα A-type ICD is required for proper self-avoidance of OSNs and Purkinje cells suggests that direct interaction of the PCDHα ICD with the WRC is necessary for self-avoidance in these cell types, while further activation of the WRC through PYK2 and other regulators may further potentiate this signaling pathway following the recruitment and enrichment of the WRC to the sites of lattice formation in the plasma membrane. Together with evidence that WRC couples guidance receptors such as Boc and HPO-30 during axon guidance and dendrite branching, and that DCC/UNC-6 signaling drives actin-dependent dendrite retraction during self-avoidance, our findings suggest that cPCDH proteins may engages the WRC to link neurite recognition to local cytoskeletal remodeling and repulsion^61–63^.

The WIRS motif is present exclusively in the PCDHα A-type ICD. However, PCDHβ and PCDHγ proteins can engage the WRC through the well-characterized heterophilic cis-dimerization of cPCDH proteins. This suggests that cis-dimerization of the clustered PCDHs may coordinate downstream signaling by distributing downstream signaling partners such as the WRC throughout the protein lattice. Importantly, PCDHαC2 proteins are the only members of the Pcdhα gene cluster that form cis-homodimers that can reach the cell surface, while all other PCDHα proteins must form a cis-heterodimer with PCDHαC2, PCDHβ or PCDHγ proteins for transport to the cell surface^9^. This feature promotes the distribution of WIRS sites throughout mixed PCDHαβγ lattices. In addition, while the PCDHγ ICD lacks a WIRS domain, previous data suggests that the PCDHγ ICD interacts with distinct protein partners that converge on shared cytoskeletal signaling pathways, including actin remodeling by ARP2/3^18,21,60^.

The data presented here support a model in which mixed PCDHαβγ recognition lattices engage distinct but convergent pathways that regulate cytoskeletal remodeling. The use of distinct but convergent signaling mechanisms by PCDHα and PCDHγ proteins is supported by in vivo studies of starburst amacrine cells and Purkinje cells^51,52^. In both neuronal cell types, single Pcdhα or Pcdhγ knockout mice exhibit mild deficits, but the double knockouts show severe deficits in self-avoidance^52^. However, in starburst amacrine cells, deletion of the Pcdhγ cluster alone produces a more substantial impact on self-avoidance than deletion of the Pcdhα cluster alone^47^. These findings suggest that both the Pcdhα and Pcdhγ gene clusters can mediate self-avoidance in the absence of the other, but they do not fully compensate for each other.

Notably, we have found that PCDHγ proteins can engage with non-clustered PCDHs that contain a WIRS motif. Specifically, co-expression of PCDHγC4 with PCDH10 enables PCDHγC4 to access the WRC in co-immunoprecipitation studies in HEK293T cells **(Extended Data Fig. 9)**. This suggests, in the absence of PCDHα proteins, the engagement of PCDHβ/γ proteins with the WRC could still play a role in the intracellular signaling events required for neurite repulsion. Together, these findings support a model in which mixed cPCDH recognition lattices engage complementary intracellular signaling modules that converge on shared cytoskeletal outputs.

In an accompanying paper, Langen et al. show that the lysine-rich sequence of the PCDHα ICD (“K-block”) is also required for neuronal self-avoidance. They propose that the ability of the K-block to form in vitro protein condensates alone, and in combination with lipids, may play a critical role in PCDH-mediated repulsion. As components of the actin remodeling machinery can undergo phase separation^64^, it is possible that the K-block sequence may play a role in organizing the WAVE-dependent signaling required for Pcdhα-mediated self-avoidance.

Future studies directed towards understanding how cPCDH-mediated actin dynamics regulate the cleavage and transcriptional activity of the cPCDH ICD are critical for a more comprehensive understanding of the mechanisms underlying neuronal repulsion and self-avoidance in mice. Previous work to establish such a link has been done for ROBO receptors, which mediate repulsive signaling at the Drosophila midline. ROBO receptors contain a WIRS within their ICD and also undergo cleavage by ADAM family metalloprotease and gamma secretase, similar to PCDH proteins. Genetic rescue experiments in ROBO deletion files suggest that both the interaction with the WAVE complex and the cleavage of the ROBO ICD are required for ROBO-mediated neuronal repulsion ^43,65^. Finally, a clearer understanding of the nuclear role of the cPCDH ICD and the mechanisms by which cPCDH-mediated signaling integrates with other repulsive and adhesive programs, such as Slit/Robo, non-clustered PCDHs, and semaphorin signaling to direct circuit formation during development, is essential to understand how molecular diversity at the surface of neurons translates into functional neural connectivity.

## EXTENDED DATA

Extended Data Figures 1-9

Extended Data Tables 1-3

## ACKNOWLEDGEMENTS

We thank Dr. Weisheng Chen and Yeonsoo Yoon for generating the PcdhαΔWIRS mouse and Dr. Stavros Lomvardas for critical comments, and members of his lab for advice on the low-titer labeling of OSNs. We thank the virology and imaging cores at the Zuckerman Institute for generating the AAVs, and for access to the spinning disk confocal microscope used in this study. We thank Dr. Jennifer Langen and Dr. Daniele Canzio for providing tissue from the PcdhαICDΔ mouse. The mass spectrometry data was performed at the Proteomics and Metabolomics Core Facility at Weill Cornell Medicine.

## AUTHOR CONTRIBUTIONS

E.K.F. and T.M. conceptualized the study and methodology. E.K.F. performed most of the experiments with assistance from J.Y., C.P., T.S., Y.S., L.N. J.Y. performed the HEK293T biochemistry experiments, C.P. performed the computational analysis of PCDHα junctions across cell types and the Cas13d knockdown experiment, T.S. and Y.S. assisted with cloning, mouse tissue preparation, and imaging. L.N. performed the basescope experiments. E.K.F. generated the figures. E.K.F. and T.M. wrote the manuscript with input from all authors. E.K.F. and T.M. contributed to the acquisition of funding to support the study.

## FUNDING

This work was funded by the National Institute of Mental Health grants R01MH108579 (T.M.), R01MH130592(T.M.) and K99MH132889 (E.K.F.).

## METHODS

### Animals

All mouse experimental procedures were performed in accordance with the rules and regulations of IACUC under protocol number AC-AABP2550 and the Columbia Zuckerman Institute Animal Care and Use Committees.

### Immunohistochemistry

Mice were deeply anesthetized using tribromoethanol (300mg/kg), then transcardially perfused first with phosphate-buffered saline (PBS), then with 4% paraformaldehyde (PFA) in PBS. The brain was dissected and post-fixed overnight at 4°C in 4% PFA. Brains were then placed in 30% sucrose solution for 24-48 hours until sunk, rinsed with PBS, and placed in O.C.T. solution for freezing and sectioning. Frozen tissue cryosections (50uM) were collected. Free-floating sections were incubated in blocking solution (PBST, 5% Donkey serum). Combinations of the following primary antibodies were used: anti-VGLUT2 (EMD Millipore, AB2251), anti-5-HT (EMD Millipore, PC177L-100UL), anti-GFP (Abcam, ab6556). Primary antibody incubations were performed in donkey serum overnight at 4 °C. After washing, secondary antibody incubation was performed for 2 hours at room temperature. Secondary antibodies used were raised in donkey and conjugated to Alexa Fluor 405, 488, 568, 633 or 647 (Jackson ImmunoResearch). Sections were mounted on slides with Fluoromount-G (Southern Biotech) prior to imaging.

### RNA sequencing data analysis

FASTQ files from GSE52564 (Barres), GSE135132 (Serotonergic scRNAseq), GSE107656 (Serotonergic TRAPseq), GSE223881 (Purkinje Neuron), and GSE158730 (Olfactory Sensory Neuron) were downloaded using the SRA toolkit. The files were mapped to the mouse genome (mm10 or mm39) using STAR, and the splice junctions were called to quantify the abundance of the Pcdhα B-type junctions within each dataset. Pcdhα junctions were quantified by subtracting the reads aligning to the Pcdhα B-type junction from the final common splice junction within the Pcdhα constant region. PCDHα isoform expression from the germinal zone and cortical plate of the developing human brain was obtained from Patowary et al 2024^32^. The GTEx data used for the analyses described in this manuscript were downloaded from GTEx_Analysis_v10_STARv2.7.10a_junctions.gct.gz on the GTEx Portal on 9/29/25.

### Basescope studies

Basescope in situ hybridization probes from ACD were designed to target the A-type or B-type unique region of Pcdhα mRNAs and to SERT **(Extended Data Table 5)**. The Basescope Duplex Assay was run according to the manufacturer’s protocol. Briefly, slides containing 15μM mouse brain sections containing the dorsal raphe or hippocampus were baked for 30min at 60 °C, followed by post-fixation in 4% PFA. The tissue was dehydrated using ethanol and treated with hydrogen peroxide. Following target retrieval, the slides were allowed to air dry overnight at RT. The tissue was then treated with Protease III for 30 minutes at 40 °C. The probes for each target gene, along with positive and negative controls, were allowed to hybridize for 2 hours at 40 °C. Following hybridization, the signal was amplified, and the red and green signal was detected according to the manufacturer’s protocol. The slides were counterstained with hematoxylin and mounted with Vectashield. Brightfield imaging was performed at 20x on a Keyence BZ-X microscope.

### Plasmid Generation

For biochemistry experiments, the pMAX backbone was digested with KpnI-HF and AgeI restriction enzymes, and the insert fragments amplified with Q5 Hot Start High-Fidelity DNA polymerase (NEB) using primers that added 18–25 bp reciprocal overlaps. The PCDHαC2 A-type and PCDHαC2 O-type inserts were amplified directly from human cDNA extracted from HEK cells using the Qiagen DNeasy kit. The PCDHαC2 B-type ICD was ordered as a gene block from IDT and amplified from the synthesized fragment. Following PCR, the products were purified with a DNA gel extraction kit (Qiagen), ligated using HiFi ligation mix according to manufacturer’s protocol (NEB), and transformed directly into DH5a chemically competent E. coli (NEB). Deletion of the WIRS motif of the PCDHαC2 A-type plasmid was accomplished using site-directed mutagenesis (NEB). Human PCDH10 was obtained from Open Biosystems and cloned into the pMAX backbone as described above. PCDH10 WIRS mutant constructs were generated through site directed mutagenesis to replace the middle two amino acids of both WIRS motifs with two alanines. All PCDH pMAX constructs were cloned as mCherry fusion proteins. Correct plasmids were confirmed by whole plasmid sequencing by Azenta.

Lentiviral plasmids were generated through digest of a LV-CMV-GFP (Addgene # 17448) DNA backbone with XbaI and SalI-HF. The PCDHαC2 isoform cDNA and ABI2 cDNAs were amplified by PCR from the pmax constructs, while BioID2-HA was amplified from MCS-BioID2-HA (Addgene # 74224) using primers with 18-24bp reciprocal overlaps. AAV plasmids were generated through restriction digestion of PZac2.1-hSyn1-BioID2-BioID2-HA (Addgene # 176855) with SnaBI. PCR inserts for hSYN1, PCDHαC2, PCDHαC2dICD, BioID2-HA, and CW3SL were ligated into the digested backbone using HiFi DNA Assembly (NEB cat # E5520S). Ligation, transformation and plasmid confirmation was performed as described above.

For the Cas13d knockdown experiments, we obtained the pXR001: EF1a-CasRx-2A-EGFP Cas13d plasmid (#109049) and the pLentiRNAGuide_001 cloning backbone (#138150) from Addgene. The Cas13d gRNAs for WAVE2, ABI2, and NAP1 were designed using https://cas13design.nygenome.org. The gRNA backboned was cleaved using BsmBI and the annealed gRNA oligos ligated by T4 ligation. The DNA sequences of all gRNA constructs were confirmed using Sanger sequencing.

### Protein-proximity labeling with BioID2

HEK293T cells were transduced with lentivirus expressing PCDHαC2(A-type):BioID2-HA, PCDHαC2(O-type):BioID2-HA or BioID2-HA alone. After 24 hours, the cells were selected with puromycin for two passages to generate stable expression. Two 10-cm dishes for each construct were treated with 5μM of D-biotin for 24 hours before protein lysis and streptavidin pulldown as previously described^38^. Expression of each BioID2 construct was examined by western blotting before and after streptavidin pulldown and by ICC. Samples were analyzed by mass spectrometry at the Proteomics Core Facility at Weill Cornell Medical School using their standard procedures. Briefly, samples were digested in trypsin, and the resulting peptides were desalted by C18 tips before they were analyzed by LC-MS. Each sample was analyzed using a data-independent acquisition (DIA) method. The resulting data was searched against the Uniprot mouse protein database using Dia-NN. Missing values were imputed using the MinProb function in Perseus. The intensity values were log-transformed and filtered to keep only those with at least three valid values in at least one experimental group. Differential analysis was performed in Perseus using default parameters and permutation-based FDR testing.

For the in vivo BioID2 screen, intracerebroventricular injection of 1*10^12 AAV viral particles expressing PCDHαC2(A-type):BioID2-HA, PCDHαC2ΔICD:BioID2-HA or BioID2-HA alone was performed on wildtype mice at P0. After 7 days, mice received daily subcutaneous injections of 24mg/kg D-Biotin (Thermo Scientific, B20656) for 5 days. After 24 hours from the last biotin injection, the mice were euthanized using C02 according to IACUC protocols. The cortex was dissected and homogenized using a 1mL Dounce homogenizer. As previously described^39^, the mouse cortex was lysed for protein, and the protein lysate was mixed with anti-streptavidin Sepharose beads (Cytiva, 17-5113-01) overnight. Following washes and elution, the expression of each construct was validated by Western blotting using an anti-HA antibody (Thermo Scientific, 26183). Three samples per construct underwent mass spectrometry analysis at the Proteomics Core Facility at Cornell University, and processing and analysis was performed as described above.

### Western blotting and co-immunoprecipitation

For Co-IP, cell lysates were prepared in a lysis buffer (20 mM Tris·HCl, pH 7.5, 150 mM NaCl, 1% Triton X-100, 1 mM EDTA, 30 mM NaF, 1 mM glycerophosphate, 1X proteinase inhibitor (Roche), and 1 mM Na3VO4), and the magnetic anti-GFP beads (MBL International, D153-11) were added to lysates and rotated at 4°C for 2 hrs. Beads were collected with a DynaMag™-2 magnet and washed for 4 times with the same lysis buffer. IP samples were denatured in sampling buffer and subjected to SDS/PAGE for Western blot analysis. For Western blots, proteins were resolved by SDS/PAGE using 4%–12% Bis-Tris gels and were transferred to PVDF membranes. Membranes were incubated with the following primary antibodies: anti-GFP (Abcam, ab6556), anti-mCherry (Abcam, ab183628), anti-HA (Thermo Scientific, 26183). Bands were visualized using HRP-conjugated secondary antibodies (Millipore Sigma).

### Cas13d RNA knockdown

Knockdown of the wave regulatory complex (WRC) was performed using Cas13d-mediated knockdown of ABI2, WAVE2, and NAP1. Knockdown efficiencies were initially validated in HEK293T cells. HEK cells were transduced with lentivirus expressing Cas13d and three lentiviruses (one expressing a gRNA targeted to each RNA). After 48 hours, the HEK293T cells were collected for RNA or fixed for immunostaining against the HA tag and ABI2 (Proteintech 14890-1-AP). qPCR was performed using primers specific for each of the WRC transcripts. The efficacy of knockdown was also evaluated by qPCR in primary cortical neurons following transduction with Cas13d and gRNA lentiviruses 48 hours after transduction.

### Primary Neuron Culture

Pcdhαβγ tricluster deletion (Pcdhαβγ^-/-^) and wildtype littermate control primary cortical neurons were obtained through timed mating of Pcdhαβγ^+/-^ breeders. At E17.5 the embryos were removed from the mother, and the cortex was isolated. The tissue was dissociated with papain with DNase I (Worthington Biochemical, LK003153) according to the manufacturer’s protocol for 15 minutes at 37 °C, followed by mechanical dissociation. Dissociated primary cortical neurons were plated at a density of 150,000 cells/well onto poly-D-lysine-coated coverslips in a 24-well plate. Primary cortical neurons were maintained for 10-14 days in DMEM/F12 + Glutamax supplemented with B27, BDNF, GDNF, and Ascorbic Acid. A low titer GFP expressing lentivirus (Addgene, 17448) or mCherry expressing AAV (Addgene,14470-AAV9) was added 2-4 days before harvesting the cell for imaging. For each experiment, the low-titer GFP-expressing lentivirus was added to multiple wells plated from an individual mouse cortex. For each experiment, neurons from an individual mouse cortex were plated at the same density onto poly-D-lysine treated coverslips (Corning #354086), fed the same media and lot, and multiple coverslips from each Pcdhαβγ genotype within the same litter were imaged. Only neurons labeled with GFP and MAP2 were imaged, and a total of three independent experiments were performed.

For the Cas13d experiments, wildtype primary cortical neurons were obtained as described above. These primary cortical neurons were transduced with a lentivirus expressing Cas13d, and lentiviruses expressing each gRNA targeting ABI2, WAVE2 and NAP1. After 2 days, the primary cortical neurons were treated with puro to select for neurons expressing the gRNAs. 48 hours before harvest, an AAV expressing mCherry (Addgene,14470-AAV9) was added at low titer to label individual neurons. For each experiment, neurons from 3 wildtype mouse cortices were mixed and then plated at 150,000 cells/well onto poly-D-lysine treated coverslips (Corning #354086). Across the conditions, neurons were fed the same media with identical reagent lots, and AAVs containing the WRC gRNAs or control gRNA were distributed across the wells containing the identical 3 mixed wild-type neurons to keep culture conditions, including the number of residual glial cells, as similar as possible. We only imaged neurons labeled with GFP (from the Cas protein), mCherry (for morphology), and MAP2 (neuronal marker), and performed three independent experiments. Knockdown efficiency of the gRNAs was tested by qPCR in the primary cortical neurons.

For rescue experiments, 1×10^12^ of each AAV expressing a PCDHαC2 rescue construct was added to the well at the time of plating the primary cortical neurons. Expression of the rescue constructs was validated using ICC for the HA tag (Thermo Scientific, 26183). A low titer GFP expressing lentivirus (Addgene, 17448) was added 2-4 days before harvesting the cell for imaging. For each experiment, neurons from Pcdhαβγ homozygous deletion mice were plated at 150,000 cells/well onto poly-D-lysine treated coverslips (Corning #354086). Across the conditions, neurons were fed the same media with identical reagent lots, and AAVs containing the rescue constructs were distributed across wells containing neurons from one mouse cortex to keep the culture conditions, including the number of residual glial cells, as similar as possible. Only neurons labeled with GFP (neuronal morphology), HA (AAV-expression construct tag) and MAP2 (neuronal marker) were imaged, and a total of three independent experiments were performed.

### Imaging and analysis of primary cortical neurons

Following 10-14 days in culture, primary cortical neurons were fixed for 10 minutes in 4% PFA and immunocytochemistry was performed using anti-GFP (Abcam, ab6556), anti-HA (Thermo Scientific, 26183), and anti-MAP2 (Neuromics, CH22103) antibodies. Z-stacks of individual neurons were imaged using a W1-Yokogawa Spinning Disk Confocal at 40x. Images were analyzed in Figi (ImageJ) using the Simple Neurite Tracer plugin. Blinded to analysis, semi-automated tracing of each neuron was performed, followed by manual quantification of the number of cross-over events (a point where two neurites overlapped) for each neuron. The number of cross-over events and total number of neurites were compared across genotypes and conditions.

### Low titer labeling and analysis of individual neurons in the mouse brain

To achieve low titer GFP labeling of individual neurons projecting into the mouse glomeruli, we allowed P0 pups to inhale 1ul of 1×10^10^ units of the AAV9-hSYN-eGFP virus. Following 8-10 days of expression, the mice were perfused, dissected, and the olfactory bulb sectioned into 50μm sections for imaging. For the PcdhαICDΔ mice, the same intranasal delivery strategy was performed, but a PHP.eB-CAG-GFP AAV was used for visualization of the projections. To achieve low titer GFP labeling of Purkinje neurons, ICV injections of 1×10^12^ units of AAV9-hSYN-eGFP in P0 mice were performed. At P35, the mice were perfused, dissected, and 50μm sagittal sections of the cerebellum were collected for imaging. Immunohistochemistry and imaging were performed as described above. For the PcdhαICDΔ mice, labeleing of individual Purkinje cells was achieved through retroorbital injection of a PHP.eB-L7/6-GFP AAV was performed at P21 and animals were perfused at P35. Quantification of olfactory sensory neurons was performed in Fiji through quantification of the GFP intensity within the defined area of a single glomerulus as labeled by VGLUT2. For Purkinje neurons, the number of self-crossing events was quantified using a 70μM x 70μM section of each image. Cross-over events were only counts if two processes overlapped within the same z-plane. Serotonergic projections were visualized across the hippocampus following immunostaining for 5-HT. Quantification of 5HT intensity was performed within regions of interest within the SLM or MO in Fiji.

### Generation of PcdhαΔWIRS mouse

PcdhαΔWIRS mice were generated in collaboration with Weisheng Chen and Yeonsoo Yoon (Leveragen) using the previously described CRISPR-EZ approach. Briefly, a gRNA (TATAACCTTCGGCAAAAAGG) targeting the WIRS site within the final constant exon of the PCDHα and a 200bp single-stranded donor template lacking the WIRS site were electroporated into B6 mouse embryos as a CRISPR/Cas9 RNP. Embryos were transplanted into a surrogate female mouse, and the F0 founders screened for on-target deletions using nanopore sequencing for amplicon analysis. Of the 19 F0 founder mice, 11 contained the PcdhαΔWIRS mutation. The F0 founders were bred, and the F1 pups were screened by nanopore sequencing for germline transmission of the PcdhαΔWIRS allele. Subsequent generations were genotyped using PCR. PcdhαΔWIRS homozygous deletion and wildtype littermate controls were generated by crossing PcdhαΔWIRS^+/-^ pairs. The PcdhαICDΔ mouse line in which the first two exons of the Pcdhα constant region are deleted were generated and obtained from Langen et al.

### Statistical Analysis

Statistical tests were performed using t-test with permutation-based FDR testing (mass spectrometry), Dunnett’s multiple comparison test (all other ANOVAs) or two-tailed t-tests as described in the text.

## EXTENDED DATA FIGURE LEGENDS

**Extended Data Figure 1: Characterization of Pcdhα A-type and B-type isoform expression. (A)** Representative images of Basescope in situ hybridization using probes specific to the Pcdhα A-type (blue) and B-type (red) mRNA in 15μm coronal sections of the dentate gyrus and dorsal raphe in adult wildtype mice. Co-staining was performed with hematoxylin to visualize individual cells. **(B)** Representative images of Basescope in situ hybridization using probes for the serotonergic transporter SERT and either Pcdhα A-type (top, blue) or Pcdhα B-type (bottom, red) in 15μM coronal section of the dorsal raphe in adult wildtype mice. **(C**) Quantification of the percentage of PCDHα B-type junctions relative to PCDHα A-type junctions across GTEx tissues with brain tissues highlighted in blue. **(D)** Expression of PCDHαC2 isoforms identified by long-read sequencing of the germinal zone and cortical plate of PCW 15-17 cortices^32^. Pcdhα1-13 and PcdhαC1 transcripts are expressed at very low levels at this early stage. **(E)** Quantification of the percent of Pcdhα A-type and B-type junction reads in bulk TRAPseq data of serotonergic neurons^36^ and scRNAseq of serotonergic neurons^35^. **(F)** Pie chart showing the percentage of cells expressing both Pcdhα A-type and B-type isoforms compared to cells expressing either alternatively spliced isoform individually within the serotonergic neuron scRNAseq dataset^35^. **(G)** Quantification of the percent of Pcdhα A-type and B-type junction reads in specific cell types of the olfactory epithelium, showing a decrease in Pcdhα B-type junctions during OSN maturation^34^.

**Extended Data Figure 2: Validation of PCDHαC2 protein proximity ligation with BioID2 in HEK293T. (A)** Immunostaining of HEK293T cells with anti-HA (green) and anti-streptavidin (red) following transduction with lentiviruses expressing CMV-driven BirA-HA alone, PCDHαC2(A-type)-BirA-HA or PCDHαC2ΔICD-BirA-HA and 24hr Biotin treatment. **(B)** Co-immunoprecipitation using anti-streptavidin agarose beads followed by Western botting for anti-HA of HEK293T transduced with lentiviruses expressing BirA-HA alone, PCDHαC2(A-type)-BirA-HA or PCDHαC2ΔICD-BirA-HA and 24hr Biotin treatment. **(C)** Box and whisker plot of the normalized log2 intensity values for the detected proteins within the HEK293T mass spectrometry datasets across conditions (n = 3 per condition). **(D)** PCA of log2-normalized intensity values from the mass spectrometry data across conditions in HEK293Ts. **(E)** Pearson correlation of log2-normalized intensity values from the mass spectrometry data across conditions in HEK293T cells.

**Extended Data Figure 3: PCDHαC2 ICD-specific interacting proteins are enriched for dendrite morphogenesis and ribonucleic acid transport in HEK293T cells. (A)** Volcano plot highlighting proteins significantly enriched for binding PCDHαC2(A-type) compared to the BioID2 alone control in HEK293T cells (n = 3 per condition). **(B)** Gene ontology enrichment analysis of the biological processes for proteins significantly enriched for binding PCDHαC2(A-type) compared to the BioID2 alone control in HEK293T cells (p<0.01). **(C)** Volcano plot highlighting proteins significantly enriched for binding PCDHαC2(A-type) compared to PCDHαC2ΔICD in HEK293T cells (n = 3 per condition). **(D)** Gene ontology enrichment analysis of the biological processes for proteins significantly enriched for binding PCDHαC2(A-type) compared to PCDHαC2ΔICD in HEK293T cells (p<0.01). **(E)** Normalized log2 signal intensity values for the WRC proteins across conditions in the HEK293T BioID2 dataset (n=3 per condition). Significance was determined using an ANOVA with BH post-hoc test.

**Extended Data Figure 4: In vivo BioID2 protein proximity ligation screen identified novel and known PCDHαC2 interacting proteins. (A)** Western blot using an anti-HA antibody to validate the expression of each hSyn-driven AAV in the whole cell lysate obtained from mouse cortices following ICV injection. **(B)** Representative images of the AAV-hSyn-PCDHαC2:BioID2:HA labeling of neurons in the cortex following ICV injection. **(C)** Signal intensity values from the mass spectrometry data for each member of the WRC across BioID, PCDHαC2(A-type) and PCDHαC2ΔICD conditions (n= 3 mice per condition). **(D)** Signal intensity values for other clustered protocadherin proteins across conditions. **(E)** Signal intensity values for previously published cPCDH-interacting proteins across conditions. Significance was determined using a permutation-based FDR test in Perseus.

**Extended Data Figure 5: PCDHα isoforms enable Pcdhβ/γ proteins to access the WRC. (A)** PCDHαs interact with ABI2, and they enable the interaction between ABI2 and a carrier protein PCDHγC3ΔEC1. HEK293T cells stably expressing ABI2-eGFP were transfected with expression constructs for PCDHαC2-mCherry, PCDHα2-mCherry, or PCDHα3-mCherry with and without PCDHγC3ΔEC1-mCherry. 24hrs later, co-immunoprecipitations were carried out using anti-GFP magnetic beads and the associations of various mCherry-fusion proteins with ABI2 were analyzed by Western blots with an anti-mCherry antibody. **(B)** Lack or weak interactions between ABI2 and PCDHβ and PCDHγ. HEK293T cells stably expressing ABI2-eGFP were transfected with PCDHαC2-mCherry, PCDHγC3-mCherry, PCDHβ16-mCherry or CYFIP1-mCherry expression constructs. Co-immunoprecipitations using anti-GFP magnetic beads were conducted 24hrs later, Association of ABI2 with various fusion proteins was analyzed by Western blotting with anti-mCherry antibody; **(C)** PCDHβ and PCDHγ can access WRC when co-expressed with PCDHαC2. HEK293T cells stably expressing ABI2-eGFP were transfected with expression constructs for PCDHαC2-mCherry, PCDHβ13-mCherry, PCDHγC4-mCherry and PCDHαC2-HA either individually or in combination (as specified in the figure). 24hrs later, co-immunoprecipitations were carried out using anti-GFP magnetic beads, and the association of ABI2 with various PCDH proteins were analyzed by Western blots probed with antibodies for mCherry, HA and GFP.

**Extended Data Figure 6: Validation of the Cas13d knockdown of the WRC in vitro. (A)** Immunostaining for ABI2 in HEK293T cells following transduction with Cas13d and empty gRNAs or three WRC targeting (including ABI2) gRNAs. **(B)** Quantification of the immunostaining results, measuring the ABI2 signal intensity relative to DAPI area in HEK293Ts. **(C)** qPCR showing a decrease in expression for each member of the WRC following transduction of Cas13d and a WRC targeting gRNA in HEK293Ts. **(D)** qPCR showing decreased expression of ABI2 following transduction of Cas13d and the WRC targeting gRNAs in primary cortical neurons. **(E)** Representative images showing expression of the PcdhαC2 rescue constructs in primary cortical neurons at 40x. Statistical significance determined using two-tailed t-tests (* denotes p<0.05, *** denotes p<0.001).

**Extended Data Figure 7: Validation of the PcdhαΔWIRS mouse. (A)** Schematic of the gRNA and ssDonor template used to target the Pcdhα WIRS for deletion. **(B)** PCR of the F0 litter following Cas9 targeting to identify founder mice containing the correct 18bp WIRS deletion (top), which was confirmed by long read sequencing of the PCR products (bottom). **(C)** PCR of a wildtype (WT) and PcdhαΔWIRS (ΔWIRS) mouse using primers to specifically amplify the A-type, B-type or shared region of the coding sequence for all Pcdhα isoforms or specifically for PcdhαC2 isoforms. **(D)** Western blot of protein from wildtype and PcdhαΔWIRS mouse cortex probed with anti-PCDHα antibody.

**Extended Data Figure 8: Time course of in vivo self-avoidance phenotypes in OSNs and Purkinje cells. (A)** Representative 40x images of GFP labeled projections from coronal sections of wildtype and PcdhαΔWIRS mice at P7 and P28; **(B)** Representative image of GFP labeled Purkinje cells within sagittal sections of the cerebellum at P7, P14, P28 and P35 (P35 image from Fig. 4d). **(C)** Quantification of the self-crossings of Purkinje cell processes within 70×70μm regions of individual cells (P14: p=<0.0001, n=10 neurons across 2 WT mice and 9 neurons across 2 PcdhαΔWIRS mice; P35 – from Fig 4b). All scale bars represent 10 µm.

**Extended Data Figure 9: PCDHγ can access WRC when co-expressed with non-clustered PCDH10.** HEK293T cells stably expressing ABI2-eGFP were transfected with expression constructs for PCDH10-mCherry, PCDH10-WIRS mutant-mCherry, and PCDHγC4-mCherry either individually or in combination (as specified in the figure). Following 24hrs, co-immunoprecipitations were carried out using anti-GFP magnetic beads, and the association of ABI2 with various PCDH proteins was analyzed by Western blots probed with antibodies against mCherry and GFP.

## EXTENDED DATA TABLES

**Extended Data Table 1:** Normalized log2 intensity values (distribution for each column centered over 0) and adjusted p-values for HEK PCDHαC2 BioID2 dataset.

**Extended Data Table 2:** Log2-transformed mass spectrometry signal intensity values and Perseus analysis output for the in vivo BioID2 dataset.

**Extended Data Table 3:** Information on the probes used for Basescope.

## Notes

### Competing Interest Statement

The authors have declared no competing interest.

