## Extended Data Tables for "A Critical Role for the WAVE Regulatory Complex in Clustered Protocadherin-Dependent Neurite Self-Avoidance"

### EXTENDED DATA FIGURE LEGENDS

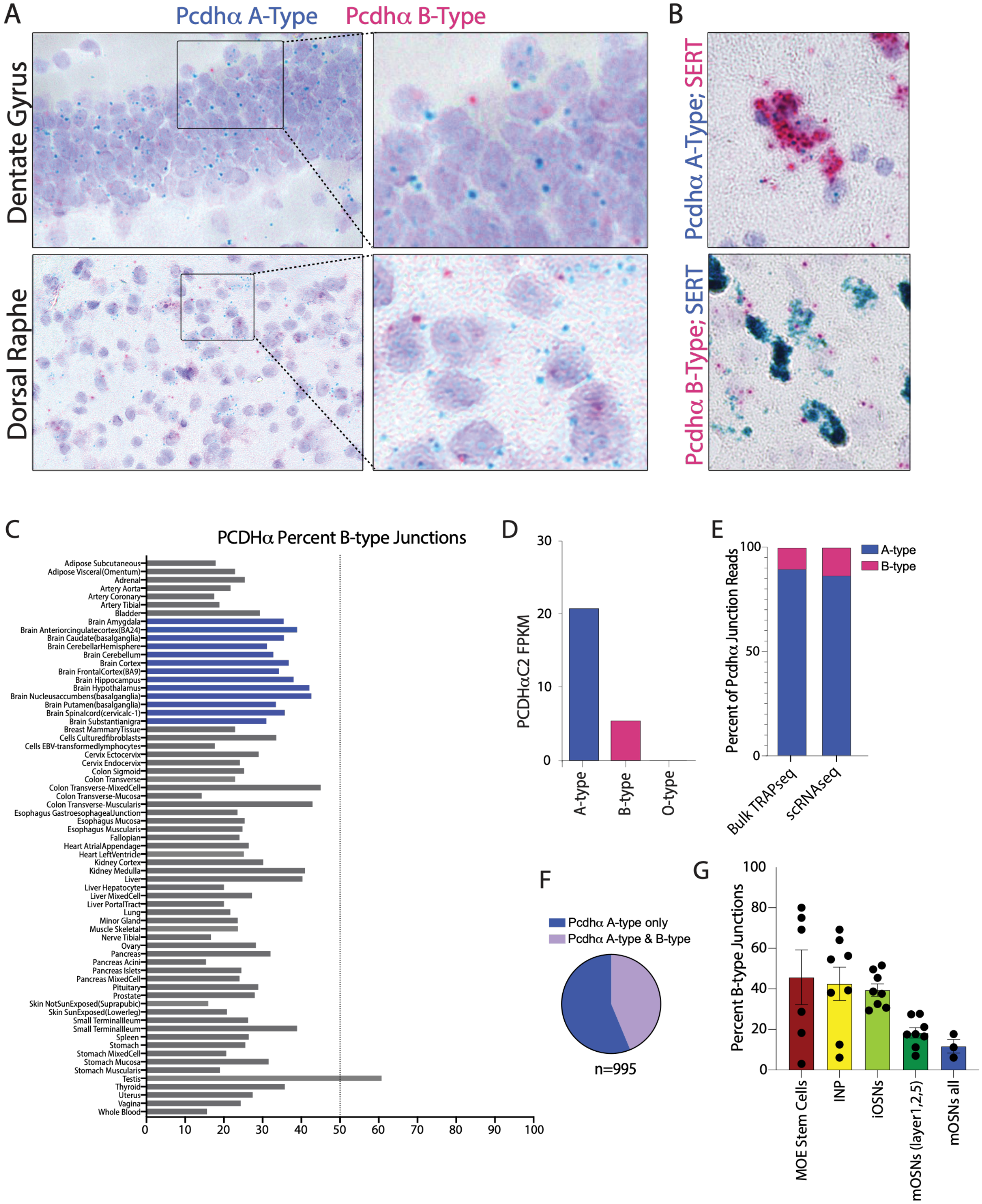



**Extended Data Figure 1: Characterization of Pcdhα A-type and B-type isoform expression.** **(A)** Representative images of Basescope in situ hybridization using probes specific to the Pcdhα A-type (blue) and B-type (red) mRNA in 15µm coronal sections of the dentate gyrus and dorsal raphe in adult wildtype mice. Co-staining was performed with hematoxylin to visualize individual cells. **(B)** Representative images of Basescope in situ hybridization using probes for the serotonergic transporter SERT and either Pcdhα A-type (top, blue) or Pcdhα B-type (bottom, red) in 15µM coronal section of the dorsal raphe in adult wildtype mice. **(C**) Quantification of the percentage of PCDHα B-type junctions relative to PCDHα A-type junctions across GTEx tissues with brain tissues highlighted in blue. **(D)** Expression of PCDHαC2 isoforms identified by long-read sequencing of the germinal zone and cortical plate of PCW 15-17 cortices[32]. Pcdhα1-13 and PcdhαC1 transcripts are expressed at very low levels at this early stage. **(E)** Quantification of the percent of Pcdhα A-type and B-type junction reads in bulk TRAPseq data of serotonergic neurons[36] and scRNAseq of serotonergic neurons[35]. **(F)** Pie chart showing the percentage of cells expressing both Pcdhα A-type and B-type isoforms compared to cells expressing either alternatively spliced isoform individually within the serotonergic neuron scRNAseq dataset[35]. **(G)** Quantification of the percent of Pcdhα A-type and B-type junction reads in specific cell types of the olfactory epithelium, showing a decrease in Pcdhα B-type junctions during OSN maturation[34].

1

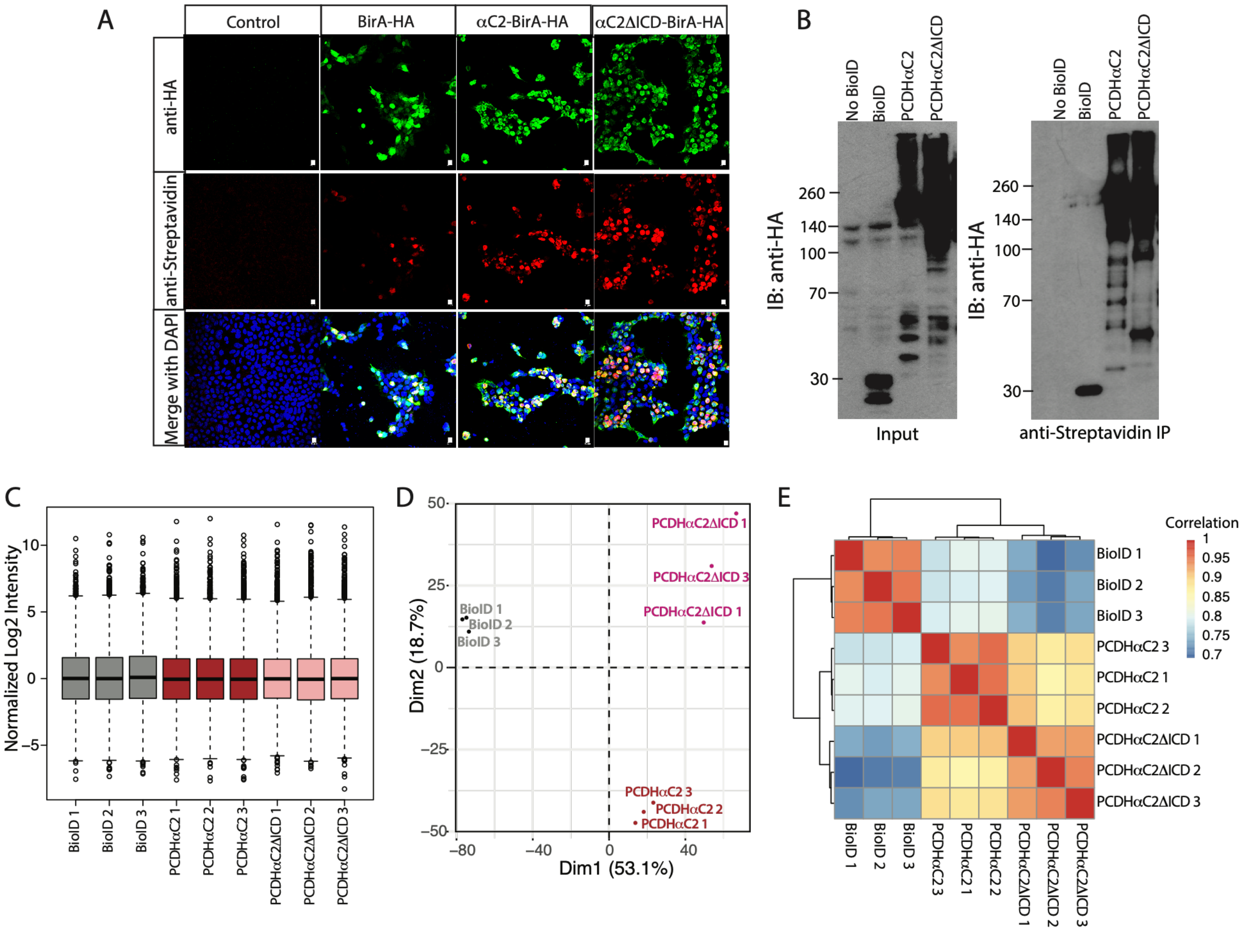


**Extended Data Figure 2: Validation of PCDHαC2 protein proximity ligation with BioID2 in HEK293T.** **(A)** Immunostaining of HEK293T cells with anti-HA (green) and anti-streptavidin (red) following transduction with lentiviruses expressing CMV-driven BirA-HA alone, PCDHαC2(A-type)-BirA-HA or PCDHαC2ΔICD-BirA-HA and 24hr Biotin treatment. **(B)** Co-immunoprecipitation using anti-streptavidin agarose beads followed by Western botting for anti-HA of HEK293T transduced with lentiviruses expressing BirA-HA alone, PCDHαC2(A-type)-BirA-HA or PCDHαC2ΔICD-BirA-HA and 24hr Biotin treatment. **(C)** Box and whisker plot of the normalized log2 intensity values for the detected proteins within the HEK293T mass spectrometry datasets across conditions (n = 3 per condition). **(D)** PCA of log2-normalized intensity values from the mass spectrometry data across conditions in HEK293Ts. **(E)** Pearson correlation of log2-normalized intensity values from the mass spectrometry data across conditions in HEK293T cells. For gel source data, see Supplementary Figure 2.

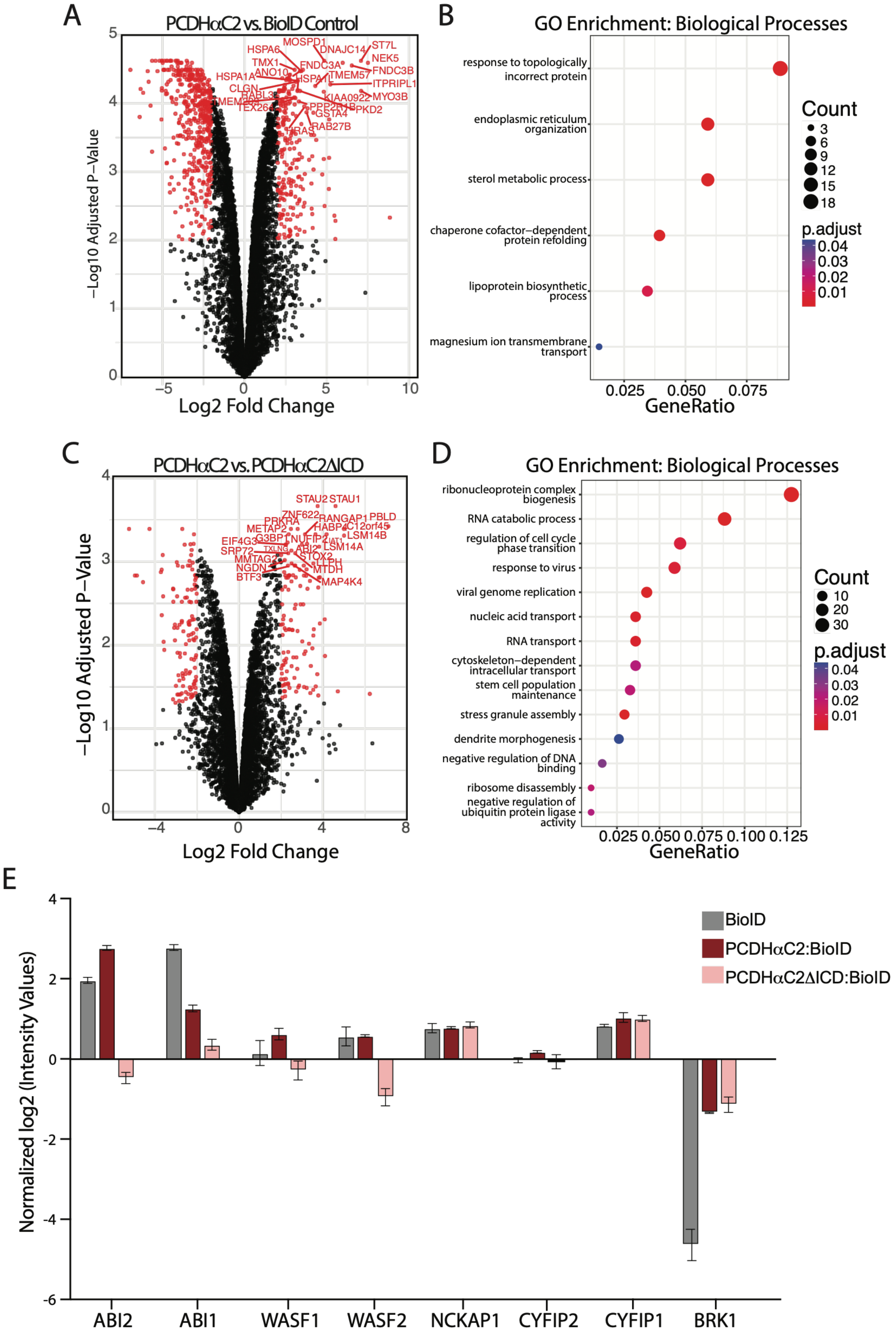



**Extended Data Figure 3: PCDHαC2 ICD-specific interacting proteins are enriched for dendrite morphogenesis and ribonucleic acid transport in HEK293T cells. (A)** Volcano plot highlighting proteins significantly enriched for binding PCDHαC2(A-type) compared to the BioID2 alone control in HEK293T cells ($n = 3$ per condition). **(B)** Gene ontology enrichment analysis of the biological processes for proteins significantly enriched for binding PCDHαC2(A-type) compared to the BioID2 alone control in HEK293T cells ($p<0.01$). **(C)** Volcano plot highlighting proteins significantly enriched for binding PCDHαC2(A-type) compared to PCDHαC2ΔICD in HEK293T cells ($n = 3$ per condition). **(D)** Gene ontology enrichment analysis of the biological processes for proteins significantly enriched for binding PCDHαC2(A-type) compared to PCDHαC2ΔICD in HEK293T cells ($p<0.01$). **(E)** Normalized log2 signal intensity values for the WRC proteins across conditions in the HEK293T BioID2 dataset ($n=3$ per condition). Significance was determined using an ANOVA with BH post-hoc test.

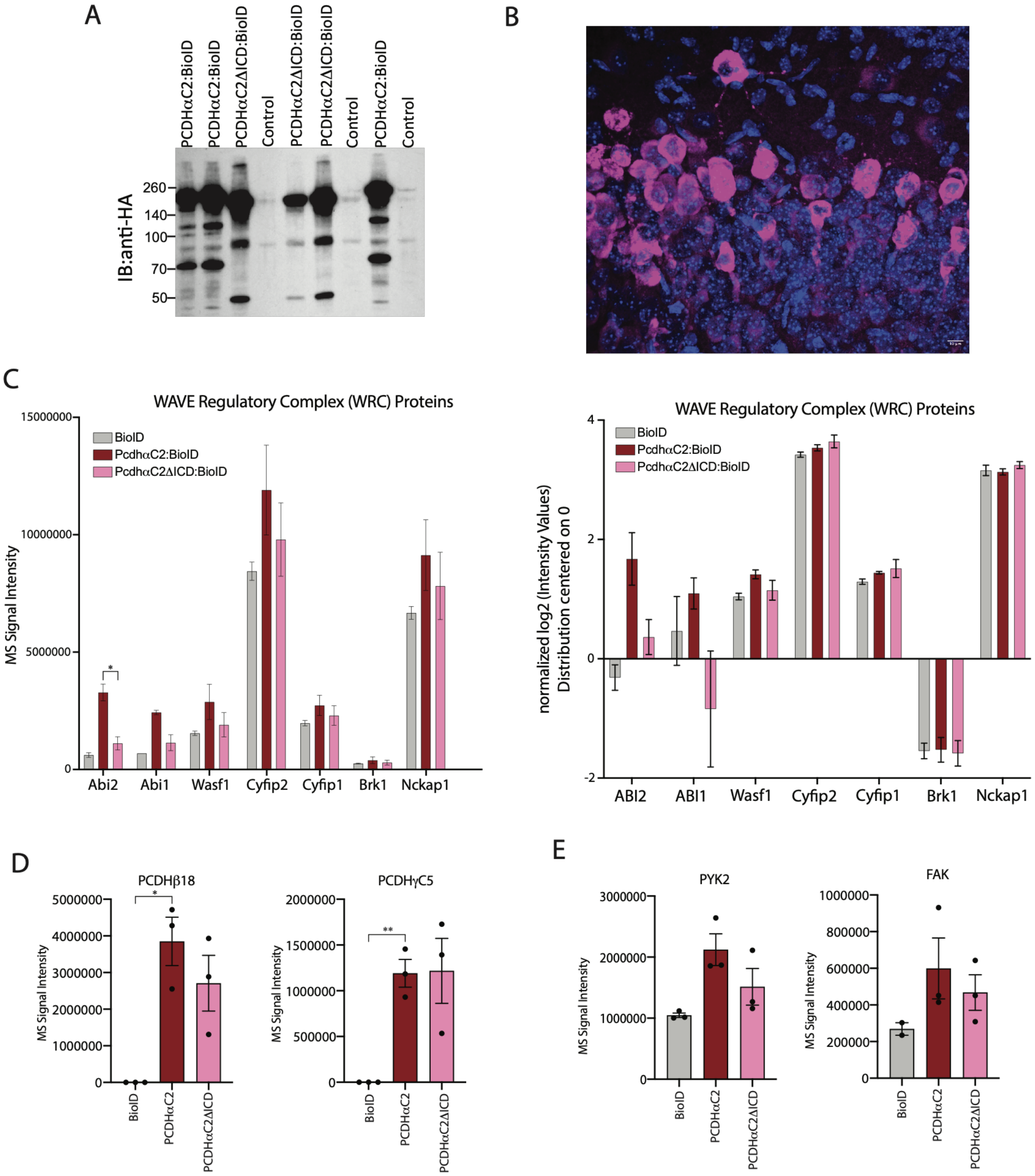



**Extended Data Figure 4: In vivo BioID2 protein proximity ligation screen identified novel and known PCDHαC2 interacting proteins.** **(A)** Western blot using an anti-HA antibody to validate the expression of each hSyn-driven AAV in the whole cell lysate obtained from mouse cortices following ICV injection. **(B)** Representative images of the AAV-hSyn-PCDHαC2:BioID2:HA labeling of neurons in the cortex following ICV injection. **(C)** Signal intensity values from the mass spectrometry data for each member of the WRC across BioID, PCDHαC2(A-type) and PCDHαC2ΔICD conditions (n= 3 mice per condition). **(D)** Signal intensity values for other clustered protocadherin proteins across conditions. **(E)** Signal intensity values for previously published cPCDH-interacting proteins across conditions. Significance was determined using a permutation-based FDR test in Perseus. For gel source data, see Supplementary Figure 3.

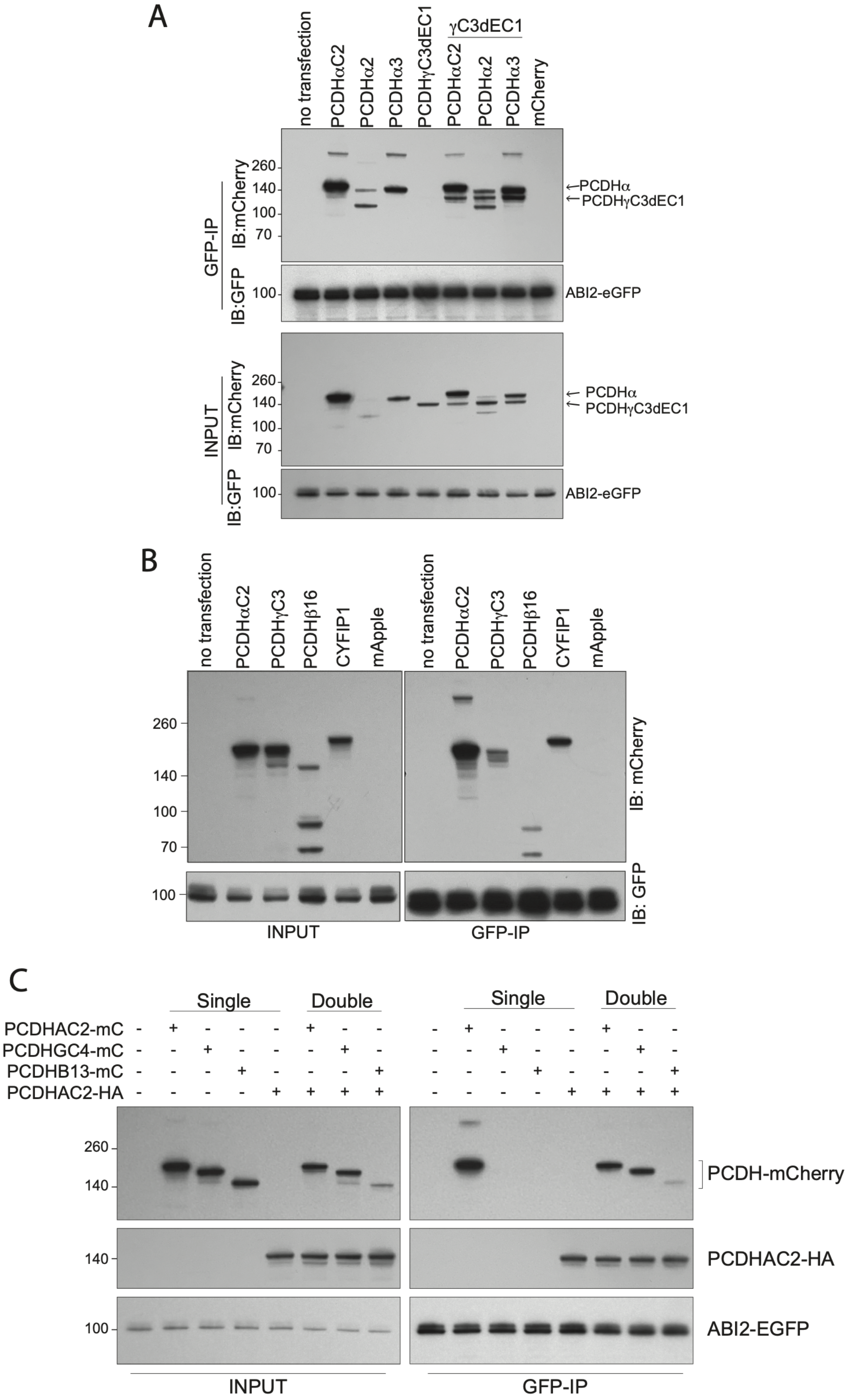

A
no transfection
PCDHαC2
PCDHα2
PCDHα3
PCDHγC3dEC1
γC3dEC1
PCDHαC2
PCDHα2
PCDHα3
mCherry
GFP-IP
IB:mCherry
260
140
100
70
←PCDHα
←PCDHγC3dEC1
IB:GFP
100
ABI2-eGFP
INPUT
IB:mCherry
260
140
100
70
← PCDHα
← PCDHγC3dEC1
IB:GFP
100
ABI2-eGFP
B
no transfection
PCDHαC2
PCDHγC3
PCDHβ16
CYFIP1
mApple
no transfection
PCDHαC2
PCDHγC3
PCDHβ16
CYFIP1
mApple
260
140
100
70
IB: mCherry
100
IB: GFP
INPUT
GFP-IP
C
Single
Double
Single
Double
PCDHAC2-mC - + - - - + - - - + - - - + - -
PCDHGC4-mC - - + - - - + - - - + - - - + -
PCDHB13-mC - - - + - - - + - - - + - - - +
PCDHAC2-HA - - - - + + + + - - - - + + + +
260
140
PCDH-mCherry
140
PCDHAC2-HA
100
ABI2-EGFP
INPUT
GFP-IP

**Extended Data Figure 5: PCDHα isoforms enable Pcdhβ/γ proteins to access the WRC.**
**(A)** PCDHαs interact with ABI2, and they enable the interaction between ABI2 and a carrier protein PCDHγC3ΔEC1. HEK293T cells stably expressing ABI2-eGFP were transfected with expression constructs for PCDHαC2-mCherry, PCDHα2-mCherry, or PCDHα3-mCherry with and without PCDHγC3ΔEC1-mCherry. 24hrs later, co-immunoprecipitations were carried out using anti-GFP magnetic beads and the associations of various mCherry-fusion proteins with ABI2 were analyzed by Western blots with an anti-mCherry antibody. **(B)** Lack or weak interactions between ABI2 and PCDHβ and PCDHγ. HEK293T cells stably expressing ABI2-eGFP were transfected with PCDHαC2-mCherry, PCDHγC3-mCherry, PCDHβ16-mCherry or CYFIP1-mCherry expression constructs. Co-immunoprecipitations using anti-GFP magnetic beads were conducted 24hrs later, Association of ABI2 with various fusion proteins was analyzed by Western blotting with anti-mCherry antibody; **(C)** PCDHβ and PCDHγ can access WRC when co-expressed with PCDHαC2. HEK293T cells stably expressing ABI2-eGFP were transfected with expression constructs for PCDHαC2-mCherry, PCDHβ13-mCherry, PCDHγC4-mCherry and PCDHαC2-HA either individually or in combination (as specified in the figure). 24hrs later, co-immunoprecipitations were carried out using anti-GFP magnetic beads, and the association of ABI2 with various PCDH proteins were analyzed by Western blots probed with antibodies for mCherry, HA and GFP**.** For gel source data, see Supplementary Figures 4-5.

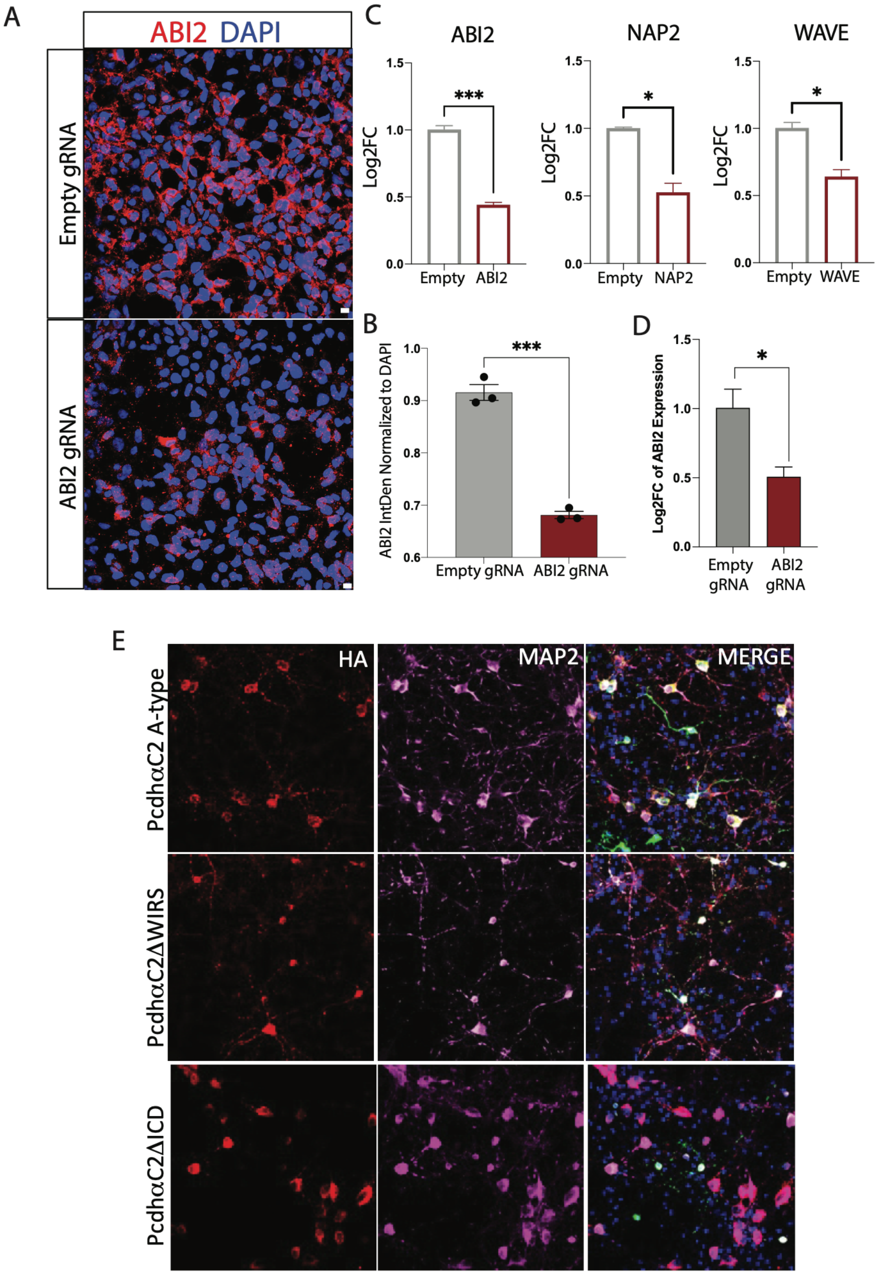


**Extended Data Figure 6: Validation of the Cas13d knockdown of the WRC in vitro. (A)** Immunostaining for ABI2 in HEK293T cells following transduction with Cas13d and empty gRNAs or three WRC targeting (including ABI2) gRNAs. **(B)** Quantification of the immunostaining results, measuring the ABI2 signal intensity relative to DAPI area in HEK293Ts. **(C)** qPCR showing a decrease in expression for each member of the WRC following transduction of Cas13d and a WRC targeting gRNA in HEK293Ts. **(D)** qPCR showing decreased expression of ABI2 following transduction of Cas13d and the WRC targeting gRNAs in primary cortical neurons. **(E)** Representative images showing expression of the PcdhαC2 rescue constructs in primary cortical neurons at 40x. Statistical significance determined using two-tailed t-tests (* denotes $p<0.05$, *** denotes $p<0.001$).

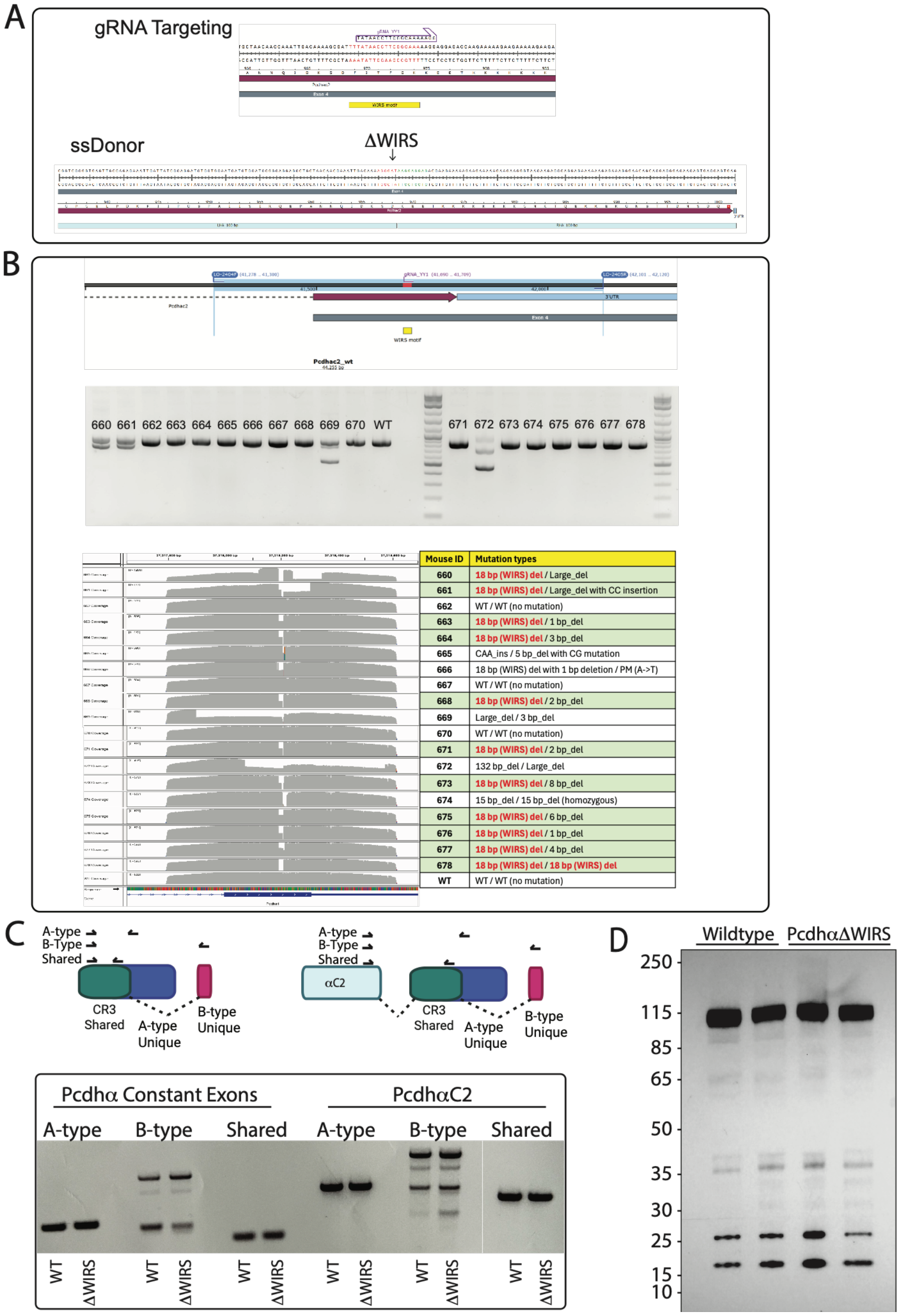


| Mouse ID | Mutation types |
| --- | --- |
| **660** | **18 bp (WIRS) del** / Large_del |
| **661** | **18 bp (WIRS) del** / Large_del with CC insertion |
| **662** | WT / WT (no mutation) |
| **663** | **18 bp (WIRS) del** / 1 bp_del |
| **664** | **18 bp (WIRS) del** / 3 bp_del |
| **665** | CAA_ins / 5 bp_del with CG mutation |
| **666** | 18 bp (WIRS) del with 1 bp deletion / PM (A->T) |
| **667** | WT / WT (no mutation) |
| **668** | **18 bp (WIRS) del** / 2 bp_del |
| **669** | Large_del / 3 bp_del |
| **670** | WT / WT (no mutation) |
| **671** | **18 bp (WIRS) del** / 2 bp_del |
| **672** | 132 bp_del / Large_del |
| **673** | **18 bp (WIRS) del** / 8 bp_del |
| **674** | 15 bp_del / 15 bp_del (homozygous) |
| **675** | **18 bp (WIRS) del** / 6 bp_del |
| **676** | **18 bp (WIRS) del** / 1 bp_del |
| **677** | **18 bp (WIRS) del** / 4 bp_del |
| **678** | **18 bp (WIRS) del** / **18 bp (WIRS) del** |
| **WT** | WT / WT (no mutation) |

**Extended Data Figure 7: Validation of the PcdhαΔWIRS mouse.** **(A)** Schematic of the gRNA and ssDonor template used to target the Pcdhα WIRS for deletion. **(B)** PCR of the F0 litter following Cas9 targeting to identify founder mice containing the correct 18bp WIRS deletion (top), which was confirmed by long read sequencing of the PCR products (bottom). **(C)** PCR of a wildtype (WT) and PcdhαΔWIRS (ΔWIRS) mouse using primers to specifically amplify the A-type, B-type or shared region of the coding sequence for all Pcdhα isoforms or specifically for PcdhαC2 isoforms. **(D)** Western blot of protein from wildtype and PcdhαΔWIRS mouse cortex probed with anti-PCDHα antibody. For gel source data, see Supplementary Figure 6.

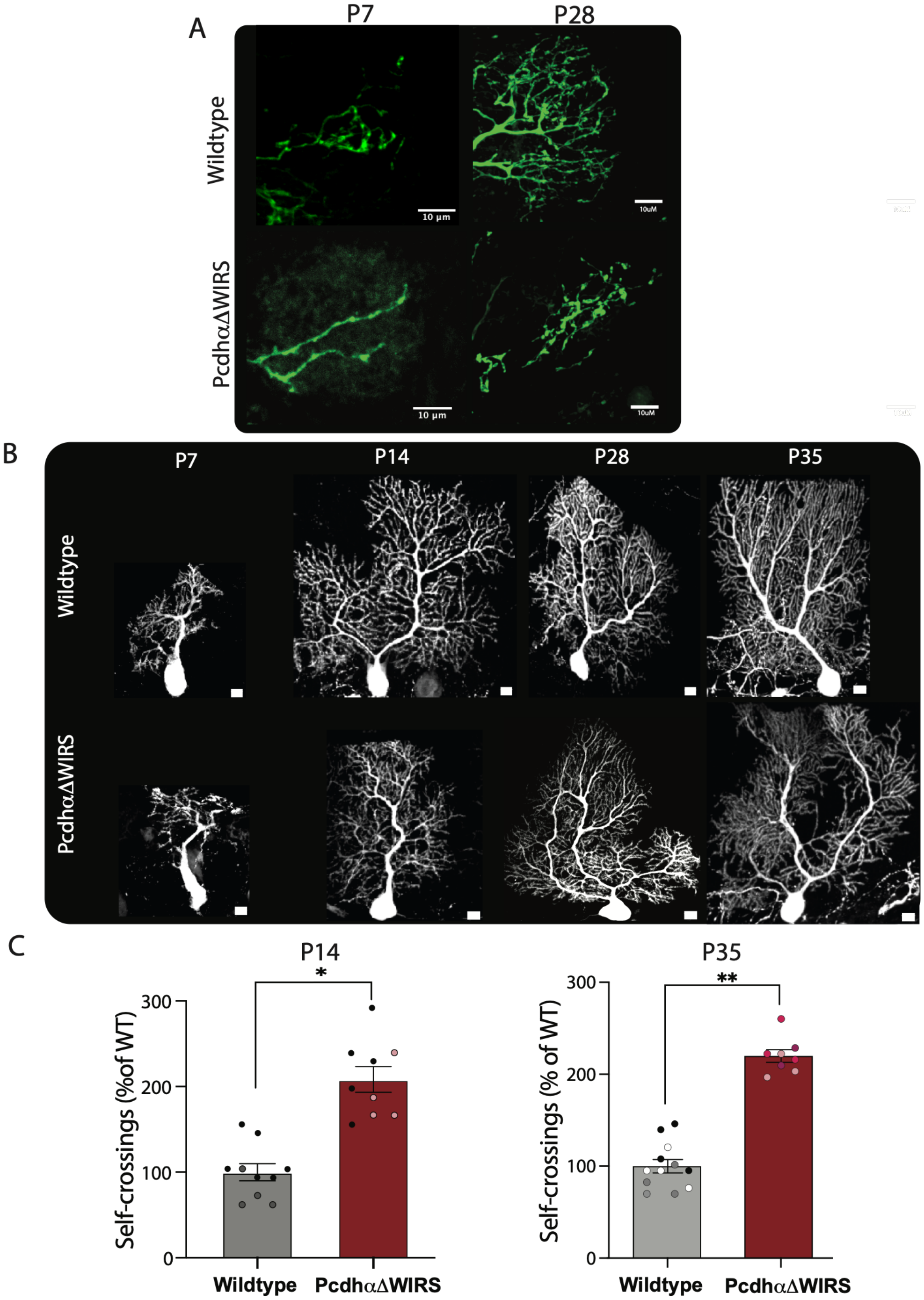



**Extended Data Figure 8: Time course of in vivo self-avoidance phenotypes in OSNs and Purkinje cells. (A)** Representative 40x images of GFP labeled projections from coronal sections of wildtype and PcdhαΔWIRS mice at P7 and P28; **(B)** Representative image of GFP labeled Purkinje cells within sagittal sections of the cerebellum at P7, P14, P28 and P35 (P35 image from Fig. 4d). **(C)** Quantification of the self-crossings of Purkinje cell processes within 70x70µm regions of individual cells (P14: $p=<0.0001$, $n=10$ neurons across 2 WT mice and 9 neurons across 2 Pcdh$\alpha\Delta$WIRS mice; P35 – from Fig 4b). All scale bars represent 10 µm.

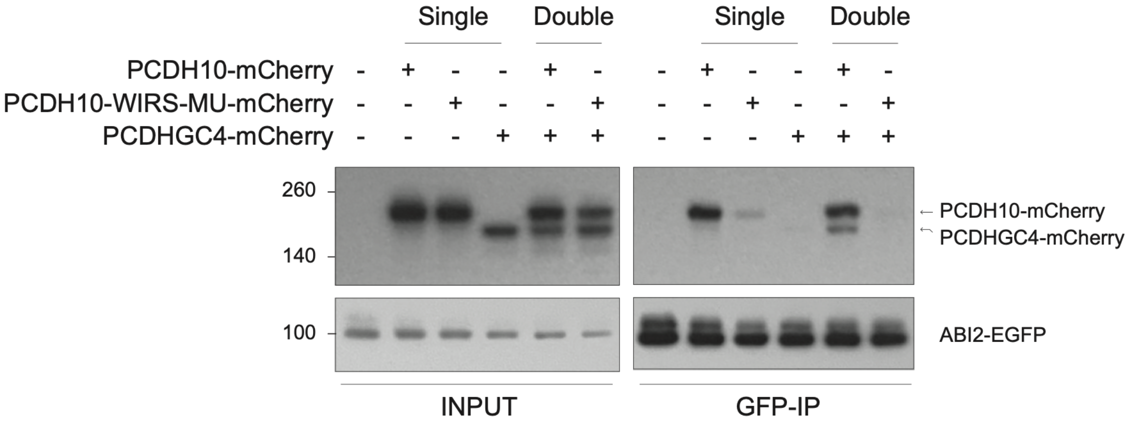


**Extended Data Figure 9: PCDHγ can access WRC when co-expressed with non-clustered PCDH10.** HEK293T cells stably expressing ABI2-eGFP were transfected with expression constructs for PCDH10-mCherry, PCDH10-WIRS mutant-mCherry, and PCDHγC4-mCherry either individually or in combination (as specified in the figure). Following 24hrs, co-immunoprecipitations were carried out using anti-GFP magnetic beads, and the association of ABI2 with various PCDH proteins was analyzed by Western blots probed with antibodies against mCherry and GFP. For gel source data, see Supplementary Figure 7.

#### EXTENDED DATA TABLES

**Extended Data Table 1:** Normalized log2 intensity values (distribution for each column centered over 0) and adjusted p-values for HEK PCDHαC2 BioID2 dataset.

**Extended Data Table 2:** Log2-transformed mass spectrometry signal intensity values and Perseus analysis output for the in vivo BioID2 dataset.

**Extended Data Table 3:** Information on the probes used for Basescope.
